# Transcript architecture controls oxytocin receptor abundance and physiological plasticity

**DOI:** 10.64898/2026.12.11.773456

**Authors:** Julia Odermatt, Raul Ortiz, Luis Ferrandez-Peral, Dietmar Schreiner, Yukiko U. Inoue, Takayoshi Inoue, Peter Scheiffele

**Affiliations:** Biozentrum of the University of Basel, Basel, Switzerland; Department of Biochemistry and Cellular Biology, National Institute of Neuroscience, National Center of Neurology and Psychiatry, Kodaira, Tokyo 187-8502, Japan

## Abstract

The regulation of oxytocin receptor abundance is fundamental for the induction of labor and lifelong alterations in brain function. Using a combination of longread and shortread transcriptomics, we uncover *Oxtr* isoform switching as a novel mechanism of receptor regulation. Interplay of alternative transcription start sites, alternative polyadenylation and upstream open reading frames results in a substantial uncoupling of *Oxtr* mRNA and protein levels in mice. We provide a mass-spectrometry-based quantitative framework for measuring endogenous OXTR protein in tissues where antibody-based measurements have been unreliable. Finally, we demonstrate that commonly used *Oxtr* reporter alleles modify transcript isoforms and dramatically alter endogenous OXTR protein abundance. Collectively, this work provides a quantitative molecular framework for measuring and interpreting endogenous OXTR expression and demonstrates that physiological regulation of OXTR abundance is achieved by transcriptional regulation and coordinated switching between transcript isoforms that differ in post-transcriptional regulation and translation.

## Introduction

Oxytocin is recognized as a key regulator of diverse physiological and behavioral processes, including labor, social behavior, memory, pain perception, stress responses, metabolism, and cardiovascular function ^1–4^. Dysregulated oxytocin signaling has been implicated in neuropsychiatric disorders such as autism, schizophrenia, anxiety, and mood disorders ^5^. Clinically, oxytocin application is a standard treatment for labor induction, but its therapeutic potential is widely explored for psychiatric and neurodevelopmental conditions ^6,7^.

Notably, labor is induced by the rapid up-regulation of oxytocin receptors rather than oxytocin itself. At the onset of labor, there is a 3-fold elevation of OXTR protein levels in the uterine myometrium, thus profoundly increasing the sensitivity of uterine smooth muscle cells to oxytocin ^8^. This early work highlighted dynamic regulation of OXTR receptor abundance as a major mechanism to control physiological states and functions. Dynamic control of oxytocin receptor protein levels is not restricted to the uterus. In the rodent brain, there are substantial shifts in oxytocin receptor abundance at parturition ^9^, across cortical development ^10^, and receptor expression levels correlate with spontaneous maternal/alloparental behavior in voles ^11^. Moreover, maternal care and early life stress were reported to modify OXTR expression levels in the brain of offspring – resulting in life-long behavioral alterations ^12–15^. Thus, insights into *Oxtr* regulation hold the potential to gain novel insights into environmental control of neural circuit development and the design of targeted approaches to modulate OXTR protein levels in disease states.

However, the mechanisms underlying developmental and physiological state-dependent regulation of OXTR protein abundance are poorly understood. A major limitation is the lack of sensitive assays to localize and quantify OXTR protein. Thus, previous work frequently employed mouse reporter knock-in alleles to visualize the receptor-expressing cells in tissues ^10,16,17^. Mechanistic studies on *Oxtr* regulation have largely focused on transcriptional mechanisms ^18^. Here, a substantial body of work highlights regulation by estrogen and impact of DNA methylation on *Oxtr* transcriptional output ^19–21^. Mutation of the DNA demethylase ten-eleven translocation 1 (*Tet1*) in mice results in increased methylation at CpG islands in the mouse *Oxtr* gene body, reduced *Oxtr* mRNA levels, and substantial alterations in social behavior ^22^.

In the initial discovery of the human OXTR gene, Kimura et al highlighted the presence of two major mRNA species ^23^. Subsequent work in mice and voles predicted multiple transcript isoforms arising from alternative transcription start sites ^22,24,25^. Most predicted isoforms share the full length *Oxtr* open reading frame whereas others may encode truncated protein isoforms ^25^. However, the resulting full length transcript isoforms, their dynamic regulation, and functional impact are unknown.

Here, we use long-read RNA sequencing of ribosome-engaged mRNAs to systematically map full-length *Oxtr* transcript isoforms in mice. We identify an array of previously undetected transcript variants, thus, substantially expanding the catalogue of mouse *Oxtr* transcript isoforms. Up-regulation of *Oxtr* at parturition is accompanied by a switch in isoform content, thus, uncovering a coordinated remodeling of the *Oxtr* transcriptome with physiological state. Notably, isoform-associated 5’ and 3’UTR features substantially modify *Oxtr* mRNA translation and stability, highlighting their functional importance in controlling protein abundance. We then developed a set of targeted mass-spectrometry assays to reliably quantify the endogenous OXTR protein in the mouse brain. Surprisingly, we identify severe de-regulation of OXTR protein levels in knock-in mouse lines employed to map *Oxtr* expression. Collectively, our study provides a critical resource for studies of OXTR regulation and highlights major control of *Oxtr* expression at alternative isoform and post-transcriptional levels.

## Results

### Alternative transcription start and alternative polyadenylation sites produce an array of *Oxtr* transcript isoforms

To define a high-confidence catalog of full-length neuronal *Oxtr* isoforms, we analyzed ribosome-associated mRNAs isolated with the Ribo-TRAP approach by single molecule long-read sequencing. Ribosome-engaged transcripts were isolated from the neuronal cell class with highest *Oxtr* expression in mouse neocortex (cortical somatostatin (SST) interneurons) and analyzed by PacBio sequencing (P25-28, *SST-Cre::Rpl22^HA^* mice, n=2, 2.23 mio HiFi reads, Figure 1A). We integrated this data with previously collected Illumina short read sequencing data ^26,27^ and polyAsite annotations ^28^. Transcripts detected by PacBio sequencing were considered *bona fide Oxtr* isoforms if they had: (1) CAGE-Seq transcription start site (TSS) support in GENCODE/FANTOM5, (2) splice junction confirmation by Illumina RNA-seq, and (3) transcription termination site (TTS) evidence from the polyAsite database. Using these criteria, we detected 18 *Oxtr* isoforms, many of them representing novel isoforms not previously recognized or annotated (Figure 1B). None of the detected *Oxtr* isoforms change the protein open reading frame (pORF). We confirmed and substantially extended previously recognized 5’UTR variants ^22^. In addition, we detected three differential 3’ UTR isoforms resulting from alternative polyadenylation sites in exon 4 (Figure 1B). The 5’UTR isoforms arise from three alternative transcription start sites initiating transcription at exon 1a (previously annotated as exon 1), a newly identified first exon (here referred to as exon 1b) and exon 3. Notably, isoforms with transcription initiation at the mutually exclusive exon 1a and 1b further use alternative splice donors to connect to the common downstream exon 2 (Figure 1B,C). A comparison of Illumina RNA-seq splice junction reads in exon 1a and exon 1b donor sites indicated that the longest version of exon 1a is the dominant form in cortical somatostatin interneurons cells whereas the exon 1b forms only make up a very small fraction of detected mRNAs (Figure 1C).

**Figure 1:**
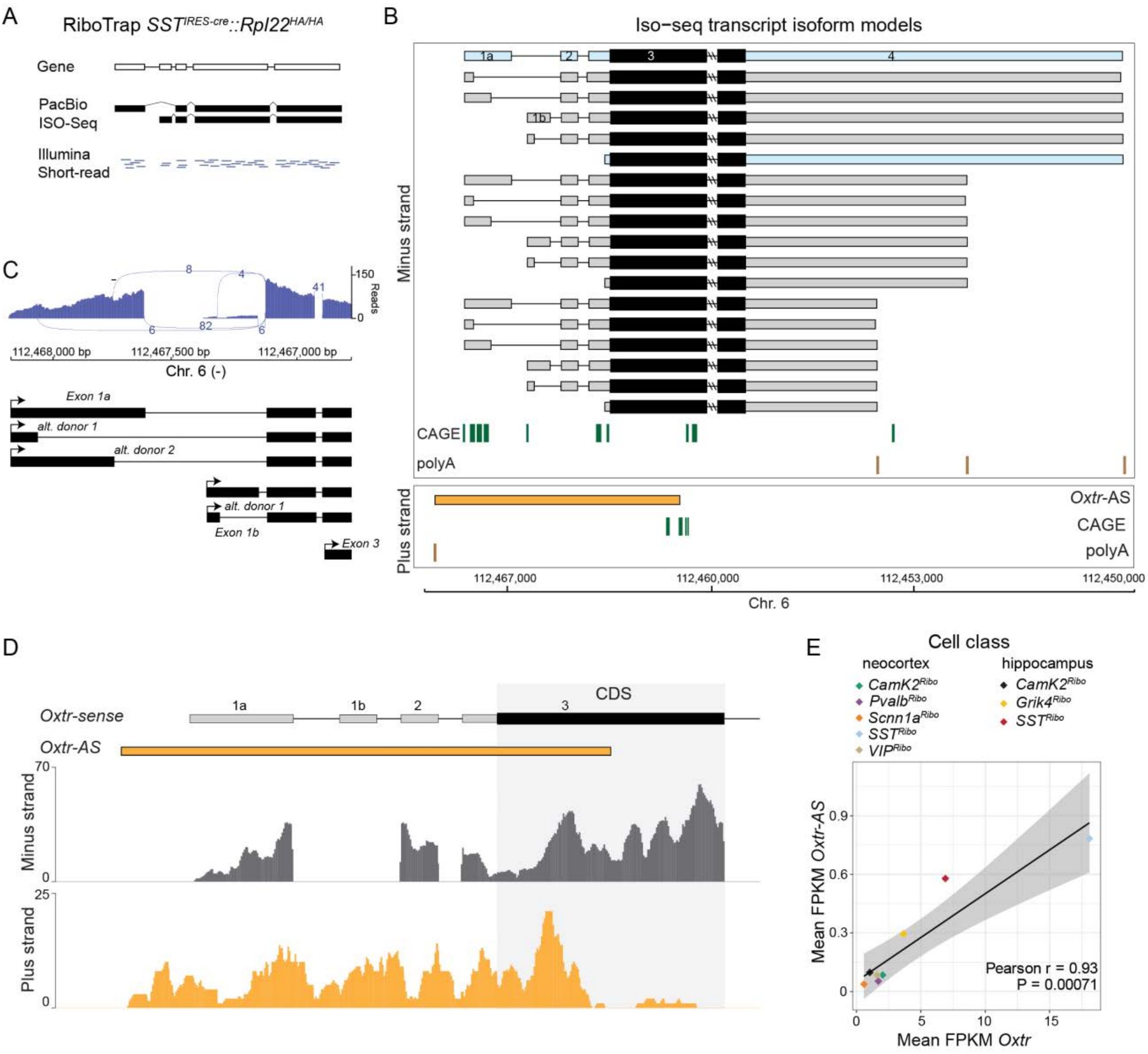
Identification of novel *Oxtr* sense and antisense transcript isoforms in the mouse brain. A) Schematic representation of PacBio Iso-seq and Illumina short-read sequencing of mRNAs isolated from *SST^Ires-Cre^ ::Rpl22^HA/HA^* mice using the RiboTag method. B) Mapped *Oxtr* full-length transcript isoforms on the minus strand. Boxes in black represent the primary open reading frame (pORF) and boxes in grey UTRs. Position of introns marked by lines. Transcript isoforms are shown to scale. Intron between exons 3 and 4 was collapsed for visualization. Previously annotated *Oxtr* isoforms are highlighted in light blue. CAGE-seq peaks from refTSS v4.1 ^42^ are indicated as green boxes. Transcription termination sites from the polyASite database ^43^ are represented as brown boxes. Usage of alternative polyadenylation sites results in short, intermediate and long 3’UTR isoforms. The *Oxtr-AS* transcript on the plus strand is marked in orange. Genomic coordinates on chromosome 6 from GRCm39 assembly. C) Sashimi plot illustrating splice junction read distribution in short-read sequencing data from SST interneurons of *Oxtr* exons 1a, exon 1b, exon 2 and 3 highlighting alternative transcription start sites and alternative splice donors. D) Representative RNA short-read sequencing tracks for minus (top) and plus (bottom) strand of *Oxtr* covering exons 1-3. Hippocampus, males, n = 3, P30. E) Correlation of sense and antisense transcript levels across neuronal cell classes isolated using RiboTRAP method from mouse neocortex and hippocampus. Mean FPKM values are plotted for *Oxtr* antisense RNA (y-axis) and its corresponding sense RNA (x-axis). Each point represents the mean of four biological replicates. Cell classes used for RiboTRAP RNA isolation are genetically-defined in indicated cre-lines (see methods for details). N = 4 per cell-type, P25-28.

### Identification of an endogenous *Oxtr* antisense transcript

In addition to novel sense transcript isoforms, we also discovered a major antisense transcript (*Oxtr-AS*) not annotated in the mouse reference genome. The *Oxtr-AS* is encoded by one long exon of 2,199bp with TSS and TTS supported by the FANTOM5 ^27^ and the polyASite databases ^28^ (Figure 1B). Interestingly, the sequence of the *Oxtr-AS* overlaps substantially with the *Oxtr* sense transcript, covering 680 nucleotides of the coding sequence in *Oxtr* exon 3 and preceding exons 2, 1b, 1a and the intervening introns (Figure 1D). Quantification of short-read RNA sequencing data from ribosome-engaged mRNAs ^26^ revealed a strong correlation of *Oxtr-AS*:*Oxtr* sense expression levels across cell types and (Pearson r = 0.93) with the *Oxtr-AS* being about 18-fold lower in expression than the sense transcript (Figure 1E). Genome-wide, antisense RNAs are detected in roughly 30% of all annotated transcripts ^29^ and can regulate sense transcript expression through multiple mechanisms, including transcriptional interference or at the level of sense RNA stability and translation ^30,31^. As we detected *Oxtr-AS* in RiboTrap preparations, a substantial pool of this antisense RNA is exported to the cytoplasm and associates with ribosomes. We tested *Oxtr-AS* impact on *Oxtr* mRNA stability and translation in luciferase reporter assays (Figure S1A). In these assays, *Oxtr-AS* (Figure S1B and S1C) did not alter translational output of reporters linked to the *Oxtr* sense transcript (Figure S1D and S2E). While the functional relevance of *Oxtr-AS* for OXTR protein expression remains to be determined, AS transcripts in other genes have emerged as important entry points for therapeutic intervention ^32^ which warrants further exploration of the *Oxtr-AS* in the future.

Collectively, these experiments uncover an array of previously unrecognized *Oxtr* full-length transcript isoforms that provide a foundation for exploring transcriptional and post-transcriptional regulation of the *Oxtr* gene.

### Cell-type and physiological states control *Oxtr* transcript isoform regulation

Oxytocin receptors undergo dynamic regulation over development, with physiological states such as pregnancy, and in neuronal cell types ^9,10^. We examined *Oxtr* isoform regulation across cortical glutamatergic and GABAergic cell types. While relative exon usage was highly similar between SST interneurons and glutamatergic cell populations (Figure S2A), we observed significantly higher exon 1a usage in parvalbumin interneurons (Figure S2B). By contrast, the usage of exonic segments encoding proximal, intermediate, and distal versions of the 3’UTR was similar across cell types (Figure S2A,B). We further explored expression of the newly mapped *Oxtr* transcript isoforms in uterus, a site of major dynamic regulation during childbirth. Bulk RNA sequencing (virgin vs post-parturient mice, 4 biological replicates per condition) confirmed the previously reported elevation of overall *Oxtr* expression in post-parturient uterus (p=0.0003) ^33^ (Figure 2A and see Figure 2B for qPCR confirmation). Remarkably, this upregulation was accompanied by a substantial shift in *Oxtr* transcript isoforms: The relative abundance of exon 1a-containing transcripts was reduced in post-parturient females whereas relative usage of pA site producing the longest 3’ UTR isoform was significantly increased (Figure 2C and see Figure 2D for qPCR confirmation of exon 1a regulation). Thus, the perinatal increase in *Oxtr* mRNA expression arises from the transcription start site in exon 3 and is associated with increased polyadenylation at the most distal pA site. These experiments uncover regulation of *Oxtr* isoforms across neuronal cell types and with physiological state.

**Figure 2:**
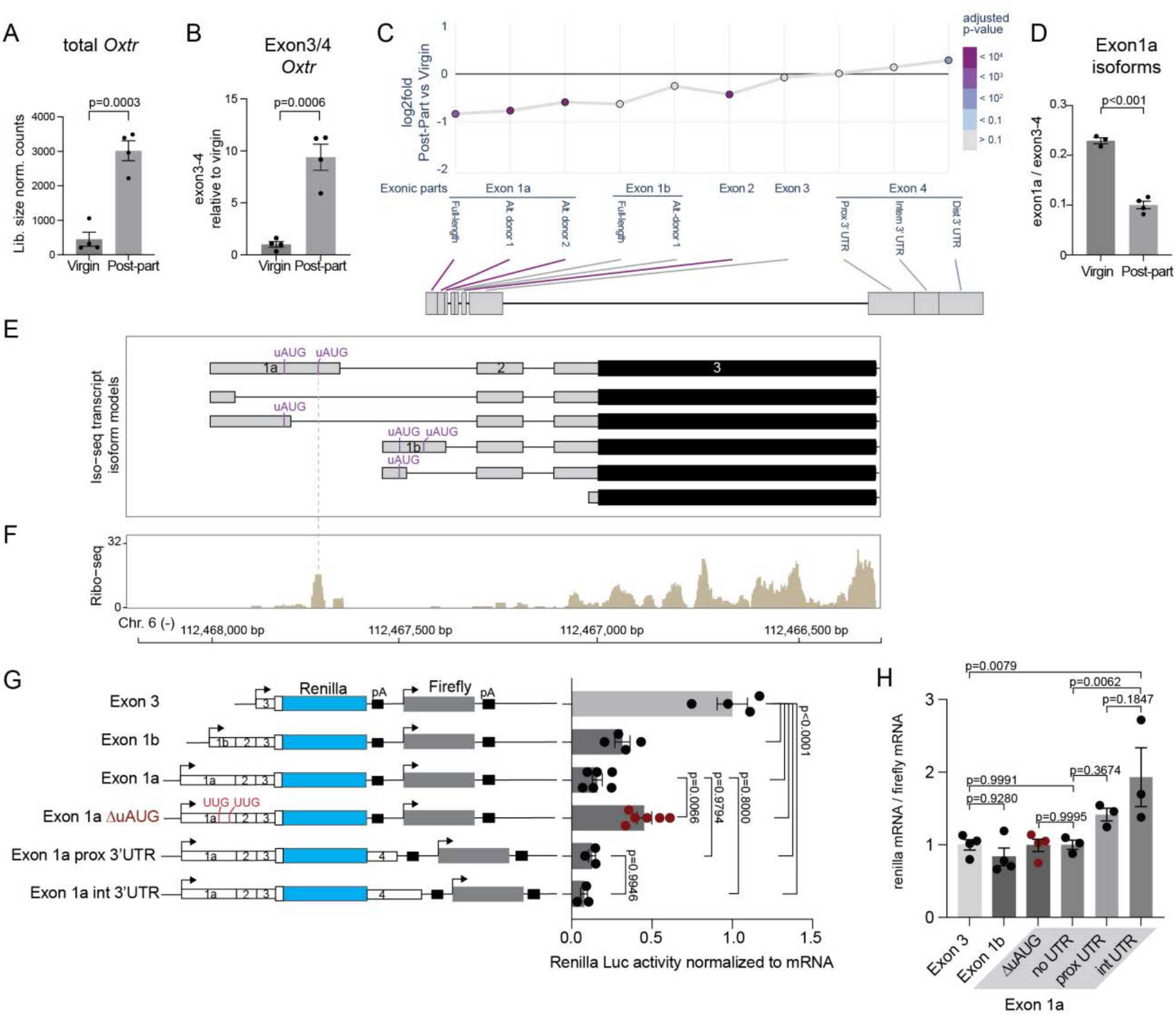
Remodeling of the *Oxtr* transcriptome at birth modifies uORFs contributing to translational regulation. A) Normalized counts of *Oxtr* reads in uterine samples from virgin and post-parturient mice. Mean and SEM, with unpaired t-test followed by Welch’s correction. N = 4 mice per condition, P67-120. B) Relative mRNA levels determined by RT-qPCR with primers targeting exon 3-4 (protein coding region of mature mRNA). Mean and SEM, with unpaired t-test followed by Welch’s correction. Uterus, n = 4 mice per condition, P67-120. C) Exon usage plot comparing post-parturient and virgin female uterine samples. Log2fold of relative exon usage on the y-axis with exonic parts defined by long-read sequencing analysis. Adjusted p-values are color-coded according to the legend. Uterus, n = 4 per condition, P67-120. D) Relative abundance of *Oxtr* exon 1a – containing mRNAs derived from the upstream alternative transcription start site, determined by RT-qPCR and normalized to the common exon 3/4 (protein coding region). Mean and SEM, with unpaired t-test followed by Welch’s correction. N = 4 mice per condition, P67-120. E) Upstream AUG start codons (uAUGs) identified in the major *Oxtr* transcript isoforms documented by long-read sequencing. F) Ribosome footprinting (Ribo-Seq) read coverage in *Oxtr* mRNA extracted from (Cho et al. ^34^). Genomic coordinates, chromosome (Chr.) number, strand and exon numbers are depicted in the plot. G) Dual luciferase assay analysis of translational efficiency of *Oxtr* transcript isoforms containing alternative 5’ and 3’ UTR sequences arising from alternative transcription start and polyadenylation sites (no 3’UTR, proximal and intermediate isoform). Right panel: Translation efficiency (Luciferase activity from rLuc over fLuc (=Protein) normalized to 2^-(Ct^ ^rLuc-Ct^ ^fLuc)^ (=RNA)). N = 3-6 cell culture wells per condition derived from 2-3 independent experiments. Mean and SEM, with two-way ANOVA followed by Tukey’s multiple comparison test. H) Relative mRNA levels normalized to isoform arising from transcription start at exon 3, determined by RT-qPCR, N = 3-4 cell culture wells per condition derived from 2-3 independent experiments. Mean and SEM, with two-way ANOVA followed by Tukey’s multiple comparison test.

### *Oxtr* isoforms impose differential translational control

All *Oxtr* transcript isoforms share an identical open reading frame but differ in 5’ and 3’ UTR sequences which may control RNA stability or mRNA translation. Interestingly, 5’UTRs encoded by exon 1a and exon 1b each contain canonical translational start codons (AUGs) followed by in-frame translational stops, thus, encoding potential upstream open reading frames (uORFs). uORFs are *cis*-acting features, typically implicated in negative regulation of translation initiation at the primary open reading frame (Figure 2E). Analysis of ribosome footprinting data from the mouse hippocampus ^34^ revealed a significant peak at the AUG of uORF2 of exon 1a (Figure 2F) and exhibits sequence features associated with increased translation initiation (Figure S3A and S3B). Collectively, these observations suggest significant translation initiation at this site. We used luciferase assays in cultured neuroblastoma cells (N2A) to test the impact of alternative 5’ untranslated regions resulting from the alternative transcription start sites. We compared translational output for transcripts arising from transcription initiation at exon 1a, exon 1b and exon 3 – the three major alternative transcription start sites. Moreover, we examined the functional relevance of the uORFs in exon 1a with luciferase reporters where the two upstream start codons were mutated to UUG (exon1a-ΔuAUG). Notably, translational output from the exon 1a- and exon 1b-containing isoforms was substantially reduced, consistent with a repressive function of the 5’UTRs. Mutation of the exon 1a uAUGs substantially de-repressed translational output as compared to the wild-type exon 1a isoform (p=0.0066) (Figure 2G). Inclusion of the isoform-specific 5’UTR sequences did not alter relative mRNA levels, indicating similar expression and stability of transcript variants in this assay system (Figure 2H). This demonstrates that the alternative *Oxtr* transcript isoforms arising from alternative transcription start sites differ substantially in translational efficiency.

We further explored the impact of the alternative 3’UTRs identified in the long-read sequencing analysis. Addition of the proximal and the *Oxtr* 3’UTR sequences of intermediate length to the exon 1a-containing reporters did not significantly alter luciferase output (normalized to mRNA levels) (Figure 2G) but slightly increased mRNA abundance for the longer 3’UTR-containing mRNAs (Figure 2H). Luciferase activity was similarly affected in reporters carrying the exon 1a ΔuAUG mutations suggesting that the 3’UTR impact is independent from the uORF regulation of the transcript isoform (Figure S3C and S3D). Taken together, our results indicate that the newly identified *Oxtr* transcript isoforms substantially differ in post-transcriptional regulation, and thus, protein output.

### Development of assays for OXTR protein quantification

The substantial isoform-specific regulation at the level of mRNA translation highlights the need for reliable methods to quantify OXTR expression at the protein level. We developed sensitive, targeted mass-spectrometry assays to quantify endogenous OXTR protein levels in the mouse brain. We first screened chemically synthesized proteotypic peptides for their suitability to quantify OXTR protein overexpressed in N2A cells. The two best performing peptides were then selected for analysis of endogenous OXTR protein in mouse tissue (Figure S4A-C and Supplementary Table 1). In cortical lysates, OXTR protein was reliably detected in wild-type brain samples and reduced to background signals in homozygous *Oxtr^KO^* mice (p<0.001, Figure 3A; individual peptides Figure S4D, E). Moreover, OXTR protein quantification in protein samples from the uterus of post-parturient and virgin female mice verified a 4-fold increase (p=0.0016) in OXTR protein levels (Figure 3B and Figure S4F, G). Collectively, these results confirm the establishment of a reproducible, robust, and specific assay for the quantitative analysis of endogenous OXTR protein levels in mouse tissue.

**Figure 3:**
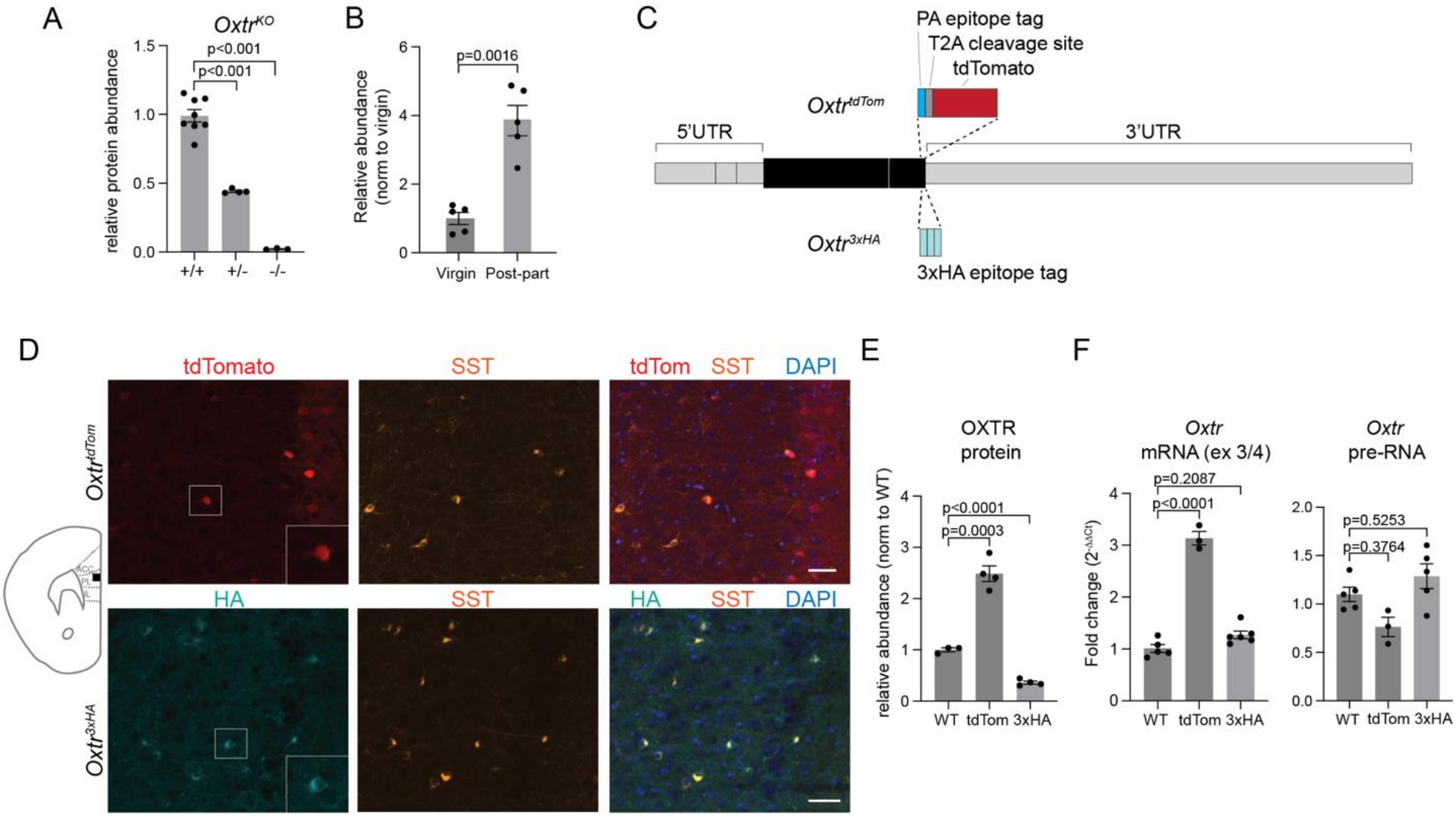
Targeted mass-spectrometry assay reveals alterations in OXTR protein levels in C-terminal tagged *Oxtr* mouse lines. A) Relative abundance of OXTR protein in neocortex of wild-type (+/+), heterozygous (+/-) and homozygous (-/-) *Oxtr^KO^* strain littermates (expressed relative to wild-type, quantification based on two proteotypic peptides). N = 3-8 mice per genotype, P29. Mean and SEM, with two-way ANOVA followed by Tukey’s multiple comparison test. B) Relative abundance of OXTR protein in uterine samples from virgin and post-parturient mice. Mean and SEM with unpaired t-test with Welch’s correction. N = 5 mice per condition, P67-120. C) Cartoon of *Oxtr^3xHA^* and *Oxtr^tdTom^* mRNA transcripts expressed in respective knock-in mouse models. Boundaries of exons depicted as boxes, UTRs in grey, protein-coding ORF in black. D) Immunofluorescence-based detection of OXTR-expressing cells in *Oxtr^3xHA^* and *Oxtr^tdTom^* mouse lines. Squared area in atlas illustration represents imaged brain area (ACC = anterior cingulate cortex; PL = prelimbic cortex; IL = infralimbic cortex). Upper panel: detection of tdTomato (red) and somatostatin (SST; orange) in *Oxtr^tdTom^* mouse line. Lower panel: detection of HA-tagged OXTR (cyan) and SST (orange) in *Oxtr^3xHA^* mice. E) Relative abundance of hippocampal OXTR protein levels in *Oxtr^tdTom^* (tdTom) and *Oxtr^3xHA^* (3xHA) mouse normalized to wild-type (WT) samples. Mean and SEM with two-way ANOVA followed by Tukey’s multiple comparison. N = 3 mice per genotype, P29-35. F) Relative mRNA levels in hippocampus determined by qPCR (primers targeting exon 3 and 4, left) and pre-mRNA levels (primers targeting intron3/4 and exon 4, right) of *Oxtr^tdTom^* (tdTom) and *Oxtr^3xHA^* (3xHA) mouse normalized to wild-type (WT). Mean and SEM with two-way ANOVA followed by Tukey’s multiple comparison. n = 3 mice per genotype, P29-35.

We then applied these assays to examine knock-in mouse lines that are used to identify OXTR-expressing cells and to infer OXTR protein levels in the mouse brain. In *Oxtr^tdTom^* knock-in mice, a short PA epitope followed by the self-cleaving T2A sequence and a tdTomato fluorescent protein are inserted before the *Oxtr* translational stop codon in exon 4 ^36^. We generated an additional knock-in line where a triple HA-epitope sequence was inserted at the same position in exon 4 (here referred to as *Oxtr^3xHA^* mice; Figure 3C and Figure S4H). Homo- and heterozygous *Oxtr^3xHA^* mice were viable and fertile and did not show obvious abnormalities. In both *Oxtr* knock-in mouse lines, tdTomato fluorescence and anti-HA immune-reactivity, respectively, were readily detected by immunostaining in cell populations compatible with *Oxtr* transcript expression pattern (Figure 3D). Surprisingly, the OXTR protein levels in these knock-in lines profoundly differed from wildtype animals. While OXTR protein levels were 2.8-fold decreased (p<0.001) in homozygous *Oxtr^3xHA^* mice, levels were 2.5-fold increased in homozygous *Oxtr^tdTom^* mice (p=0.0003) (Figure 3E). To uncover the source of these unexpected and severe alterations in protein levels we examined *Oxtr* mRNA levels by quantitative PCR and short-read sequencing. We observed that *Oxtr* mRNA levels in the *Oxtr^tdTom^* cortex were significantly increased (p<0.001) (Figure 3F, left panel). Notably, pre-mRNA levels were unaltered indicating that the elevation of mature mRNAs results from increased mRNA stability in the knock-in mice (Figure 3F, right panel). By contrast, mRNA levels and pre-mRNA levels in *Oxtr^3xHA^* mice were unaltered as compared to wild-type mice (Figure 3F).

These changes in OXTR protein levels in the knock-in mouse models were surprising because the 3xHA epitope and tdTomato tags were inserted at the same position in the *Oxtr* gene. To better understand the differential impact on mRNA and protein abundance, we analyzed transcripts in the wild-type and knock-in alleles by short read sequencing. Gene level quantification of transcript levels confirmed the elevation of *Oxtr* mRNA levels in *Oxtr^tdTom^* mice (Figure 4A). Considering the unaltered pre-mRNA levels (Figure 3F) this suggests that the substantial increase in OXTR protein expression in this knock-in line arises from increased RNA stability. Notably, in *Oxtr^tdTom^* mice, the relative abundance of the longest 3’UTR transcript isoforms was substantially increased as compared to wild-type tissue (Figure 4B). This suggests that the PA-T2A-tdTomato tag insertion modifies alternative polyA site choice in the mRNA, resulting in increased mRNA stability and protein output. When inspecting the read distribution across the *Oxtr* gene we observed an unusual accumulation of reads in the 3’UTR in samples derived from wild-type mice (Figure 4C). Such an accumulation can arise from mRNA cleavage and re-capping of 3’UTR fragments, generating stable mRNA species that distribute independently from the main open reading frame^37–39^. Quantitative assessment of sequence coverage across the three alternative 3’UTRs demonstrated 2-4-fold increase in coverage of the long, intermediate and short 3’UTR segments as compared to the open reading frame in wild-type mice. Importantly, this 3’UTR read accumulation was substantially reduced in *Oxtr^3xHA^* mice but maintained in *Oxtr^tdTom^* mice (Figure 4B). Thus, the substantial alterations in OXTR protein levels produced from knock-in alleles are associated with alterations in 3’UTR transcript isoforms. In aggregate, our work uncovers post-transcriptional control as a major mechanism for the regulation of OXTR protein abundance in mice.

**Figure 4:**
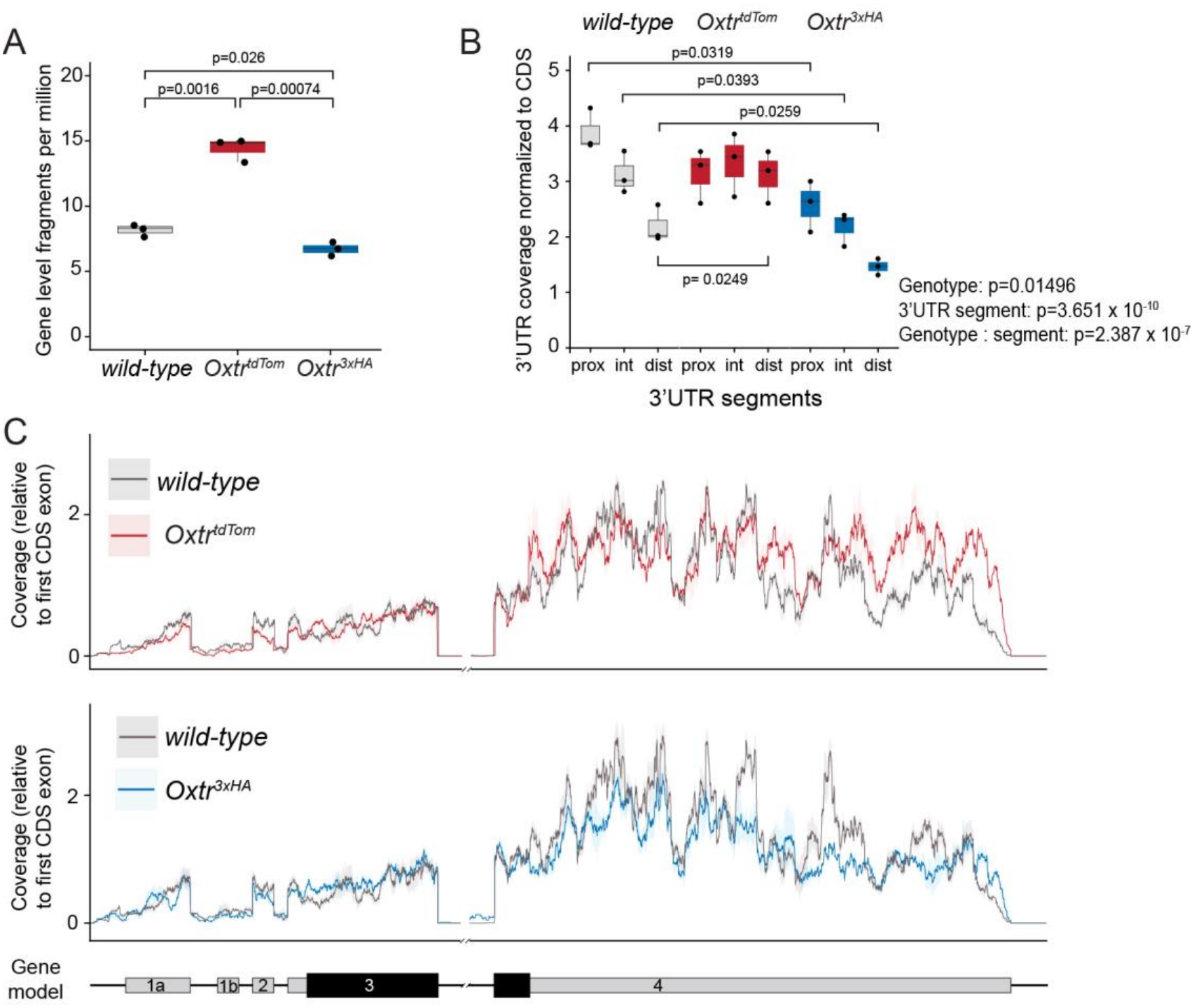
C-terminal tagging of *Oxtr* results in perturb sequence coverage across the 3’ UTR. A) Gene level expression determined by short-read RNA sequencing and shown as fragments per million (FPM) between wild-type, *Oxtr^3xHA^* and *Oxtr^tdTom^* mouse lines. Hippocampus, n = 3 mice per genotype, P29. Mean and SEM with Welch’s t-test followed by Holm’s correction for multiple comparisons. B) Coverage of proximal (prox), internal (int) and distal (dist) 3’ UTR by RNA seq normalized to coding sequence (CDS) between wild-type, *Oxtr^3xHA^* and *Oxtr^tdTom^* mouse lines. Hippocampus, n = 3 mice per genotype, P29. Mean and SEM with Type III ANOVA from a linear mixed effect model was used to test the effects of condition, region, and their interaction. Pairwise condition comparisons within regions were performed using estimated marginal mean contrasts with Holm correction. C) RNA-seq coverage of *Oxtr^tdTom^* (upper panel) and *Oxtr^3xHA^* (lower panel) relative to wild-type. Lines represent coverage mean, ribbon shows ± SEM. Coverage of non-common region (3xHA or PA-T2A-tdTom sequences inserted in the knock-in) are excluded and coverage up- and downstream is linked together. Long-read sequencing-based gene model shows UTRs in grey, protein-coding ORF in black. Intron between exon 3 and 4 is truncated.

## Discussion

Dynamic regulation of the oxytocin receptor provides a fundamental mechanism for modifying behavioral responses related to maternal care, social recognition, anxiety, and aggression ^4,18,40^. In this work, we uncover a major role for *Oxtr* transcript isoforms and post-transcriptional regulation in the physiological control of OXTR protein abundance. Through cell type-specific long-read sequencing and short-read sequencing approaches, we identify an array of *Oxtr* transcript isoforms and their regulation by physiological states. Notably, most of these isoforms encode the identical OXTR protein, but substantially differ in their UTRs, highlighting a major, previously unrecognized layer of post-transcriptional regulation.

The catalogue of *Oxtr* transcript isoforms reported here provides a critical resource for exploring mechanism underlying *Oxtr* transcriptional control. We demonstrate regulated isoform choices during pregnancy and across neuronal cell types. At birth, the rapid elevation of OXTR protein is driven by a switch in alternative transcription start sites resulting in transcript isoforms lacking the extended 5’UTR which suppresses protein output, thus, linking isoform choice and translational output to a physiological state. Notably, translation of the 5’UTR arising from the alternative transcription start site in exon 1a can be further regulated through the use of alternative splice donor sites that eliminate the repressive uORF from the transcript.

The surprising detection of an *Oxtr-AS* transcript introduces another potential level of regulation. Endogenous antisense transcripts can impact gene expression through an array of molecular mechanisms ^31,41^ and our initial *in vitro* experiments did not uncover an impact on *Oxtr* mRNA translation. Thus, more extensive, targeted studies will be needed to probe the function of the *Oxtr-AS* transcript.

A key methodological advance in this work was the development and validation of targeted proteomics assays to quantify endogenous OXTR protein levels. Due to their low expression and high hydrophobicity many GPCRs are notoriously difficult to monitor ^18^. The knock-out validated assays uncovered a substantial uncoupling of *Oxtr* mRNA and protein levels in the mouse brain. Moreover, we demonstrate that commonly used *Oxtr* reporter alleles substantially alter corresponding receptor protein levels by modifying mRNA stability and alternative polyadenylation. Collectively, our findings uncover alternative transcript architecture as a critical layer of post-transcriptional control over *Oxtr* expression, acting at the level of translation initiation and RNA stability. A deeper understanding of these regulatory mechanisms may open new avenues for therapeutic strategies that selectively modulate physiological OXTR plasticity.

## Author contributions

This work was jointly conceived by J.O., R.O., and P.S.. J.S., R.O., L.F.-P. and D.S. performed and analyzed experiments, T.I. and Y.I. shared transgenic mice. The manuscript was written by J.O. and P.S. with editing provided by all authors.

## Acknowledgements

We are grateful to Oriane Mauger for insightful comments on the manuscript and Caroline Bornmann and Sabrina Innocenti for excellent technical support and Myrto Panopoulou for sharing data and insights from related experiments. We thank Michelle Gut, Nicole Beuret, and Maria Hondele for generous advice and help with generating stable cell lines. The authors thank staff of the Quantitative Genomics Facility Basel, University of Basel Mouse Core Facility, the Biozentrum Imaging Core Facility, Biozentrum Proteomics Core Facility, The Centre of Competence for Scientific Computing (SciCORE, in particular Wandrille Duchemin) and Centre for Transgenic Models Basel for expert assistance. This work received funding through the Biozentrum International PhD Fellowship program (J.O.), an EMBO long-term fellowship (to R.O.), a Swiss National Science Foundation (SNSF) postdoc fellowship (to L.F.P.), and from the Biozentrum of the University of Basel, and SNSF project grants to P.S. (#200795 and #10008188). The funders had no role in the design of the study; in the collection, analyses, or interpretation of data; in the writing of the manuscript, or in the decision to publish the results.

## Methods

### Animals

All procedures involving animals were approved by and performed in accordance with the guidelines of the Kantonales Veterinäramt Basel-Stadt, Switzerland. Male and female mice were used, unless indicated otherwise. Age of the animals is indicated in individual experiments. All mouse lines were maintained on a C57BL6/J strain background. Mice were housed under a 12h light-dark cycle (6:00 am – 6:00 pm) with food and water ad libitum. All experiments were performed during the light cycle.

### Transgenic mouse lines

*Oxtr^tdTom^* knock-in mice were previously reported ^36^ (RIKEN RBRC 12289, JAX #037580). The *Oxtr^3xHA^* knock-in mouse line was generated using CRISPR-Cas9-mediated homology-directed repair. Guide RNAs were designed to target the genomic locus of the *Oxtr.* Candidate guide RNAs were selected based on predicted on-target activity and minimal off-target potential. A triple HA-epitope was inserted by homology-directed repair using single-stranded donor DNA. CRISPR reagents, including recombinant Cas9, guide RNA and the donor template were injected into fertilized mouse zygotes. Injected embryos were transferred into pseudo pregnant recipient females to generate founder animals. Genomic DNA was isolated from offspring and screened by PCR using primers outside the homology arms and within the inserted sequence to identify animals carrying the correctly targeted knock-in allele.

### HA immunoprecipitation and Western blot

Brain tissue was lysed in RIPA buffer (50mM Tris-HCl, 150mM NaCl, 5mM EDTA, 0.5% SDC, 0.1% SDS, 1% TritonX-100) at a tissue-to-buffer ratio of 1:20 (w/v; approximately 250mg tissue in 5ml buffer) using a glass homogenizer. Lysates were centrifuged at 16’000 x g for 20 min at 4°C, and the supernatant were collected. For immunoprecipitation, 1.8ml of lysate was incubated with 18 µl anti-HA beads (Thermo fischer; Ref. 88837) for 4h at 4°C with rotation. An aliquot of the lysate was retained as input and mixed with 4x Laemmli buffer (Roth; Ref. K929.1) before heating at 95°C for 3min. Following incubation, the beads were washed four times with 1ml RIPA buffer. After the final wash, bound proteins were eluted by adding 50 µl 1x Laemmli sample buffer. Samples were heated for 3min at 95°C before subsequent analysis by SDS-PAGE.

Protein samples were separated by SDS-PAGE (BioRad; Ref. 4561096EDU) and transferred onto a membrane (BioRad; Ref. 1704157EDU). Membranes were blocked for 1h at room temperature in TBS-T containing 5% milk (AppliChem; Ref. A030,0500). Membranes were rinsed with TBS-T before incubating with primary antibodies rat anti-HA (Roche; Ref. 11867431001) and rat anti-GAPDH (Biolegend; Ref. 607902) overnight at 4°C in TBS-T containing 5% BSA (Sigma; Ref. A9647). On the following day, membranes were washed three times with TBS-T and incubated with HRP-conjugated secondary antibody (Jackson; Ref. 112-035-143) for 1.5h at room temperature. Following three additional washing steps with TBS-T, protein signals were detected using enhanced chemiluminescence (Advansta; WesternBright Quantum HRP substrate, Ref. K-12042-D10) and imaging system from BioRad (ChemiDoc M4).

### Cell lines

Human embryonic kidney cells (HEK293T) or mouse Neuroblastoma (N2A - ATCC; Ref. CCL-131) cells were maintained in DMEM (Sigma; Ref. D5796) containing glucose (4500mg/l) supplemented with 10% fetal calf serum (BioConcept; Ref. 2-01F30-l) and penicillin/streptomycin (Sigma; Ref. P4333) at 37°C / 5% CO_2_.

*Oxtr-*expressing stable HeLa cell lines were generated based on the FlpIn system (Invitrogen) allowing stable integration of pcDNA5-based constructs. Parental HeLa cells containing FRT sites ^44^ were used to obtain monoclonal cell lines after selection with 0.3mg/ml hygromycin B (Thermo Fischer; Ref. 31282-04-9). Correct integration of the sequence of interest was verified in all cell lines by PCR using primers located outside the FRT sites and within the inserted sequence.

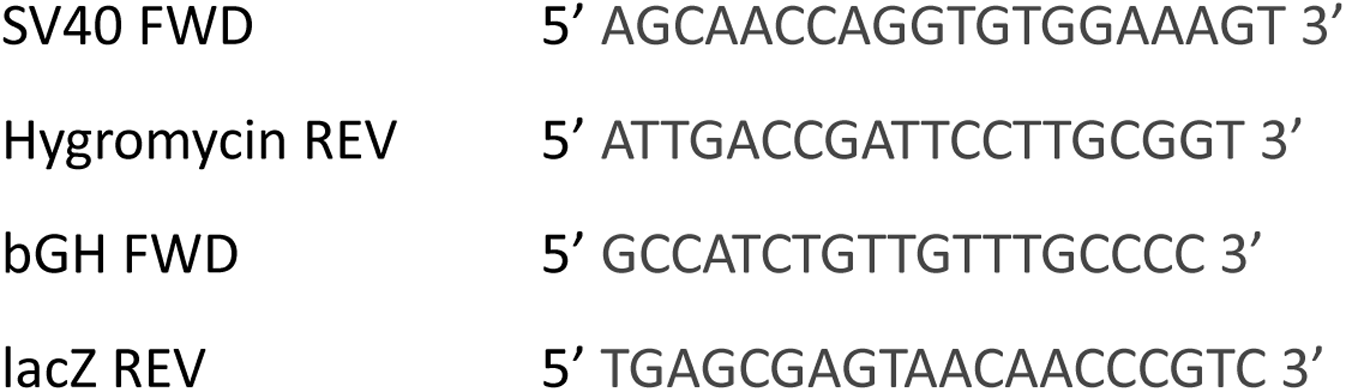

### Luciferase Assays

*Oxtr* 5’ and 3’ UTR sequences were amplified from genomic DNA or 5’UTR sequences with point-mutations were ordered as gBlocks from IDT and inserted into the dual luciferase psiCHECK-2 vector (Promega). N2A cells were plated at 200,000 cells/well in a 12-well plate. After 24h, cells were transfected with 500ng dual luciferase construct containing different 5’ and/or 3’ UTRs of *Oxtr*. Cells were collected after 8 hours for processing using the Dual-Luciferase reporter assay kit (Promega, Ref. E1910) or for purification of RNA. Renilla and firefly luciferase activity was measured using a Tecan Spark plate reader and Renilla luciferase activity was normalized to firefly activity. mRNA levels were quantified by RT-qPCR using primers against Renilla and Firefly (see qPCR primer table below). Absence of DNA contamination was controlled by processing negative control samples where reverse transcriptase was omitted from the protocol. Translation efficiency was calculated by plotting luminescence (Renilla/firefly) over 2^-(Ct renilla - Ct firefly).

### Lentiviral infection

*Oxtr-*expressing HeLa cells were seeded at a density of 40’000 cells per well in 12-well plates, with three replicates per cell line. Cells were transduced overnight with *Oxtr*-Antisense or Scrambled-Control viral particles (Vector Builder) at a multiplicity of infection (MOI) of 1 in the presence of polybrene (Vector Builder; 5µg/ml). The following morning, the viral supernatant was removed and replaced with fresh growth medium (DMEM (Sigma; Ref. D5796) containing glucose (4500mg/l) supplemented with 10% fetal calf serum (BioConcept; Ref. 2-01F30-l) and penicillin/streptomycin (Sigma; Ref. P4333)). Two days after transduction, cells were split into four wells of 24-well plate by transferring 20 µl of cell suspension per well. Selection was performed using 300µg/ml geneticin (G418; BioConcept; Ref. 4-15F01-H). Six days later (day 9 post-transduction), the medium was replaced with fresh medium lacking geneticin. One to two days after the medium change (day 10-11 post-transduction), cells were harvested. Two wells were used for luminescence measurements and two wells for RNA isolation. Prior to collection, wells were washed once with 1x PBS. For luminescence assays, cells were lysed in 100 µl of 1x Passive lysis buffer (Promega) supplemented with RNase inhibitor (200U/ml; Promega, Ref. N2615). For RNA isolation, cells were lysed directly in 500 µl of TRIzol reagent (Sigma T9424).

### RNA analysis

For RNA isolation, brain, uterus tissue or cultured cells were dissected or washed in ice-cold PBS respectively, flash-frozen in liquid nitrogen and stored at -80°C until the day of RNA isolation. Flash-frozen tissue was homogenized in 1 ml TRI Reagent (Sigma T9424) using zirconium oxide beads (Next Advance, #ZrOB015) and a Bullet Blender 24 Gold homogenizer (Next Advance). The homogenized samples were thoroughly mixed with 200 µl chloroform (Sigma; Ref. 2432). Samples were centrifuged at 16’000 g, at 4°C for 15 min. The aqueous phase was used for RNA purification with the RNeasy Mini kit (Qiagen 74104) or RNeasy Micro kit (Qiagen; Ref. 74004) following the manufacturer’s instructions, including on-column DNaseI-treatment to remove traces of genomic DNA (Qiagen; Ref. 79254). 0.1-0.3µg of total RNA was reverse transcribed using random hexamers (Promega; Ref. C1181), Oligo(dT)_15_ primers (Promega; Ref. C1101) or strand-specific *Oxtr* primers and superscript III reverse transcriptase (Invitrogen; Ref. 18080044).

Reverse transcriptase primers:

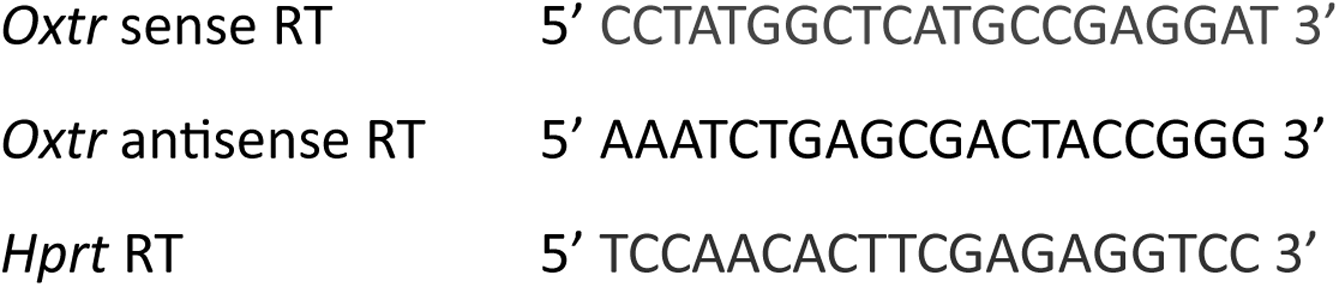

For qPCR assay, cDNA was diluted 1:5 after reverse transcription and further used for SYBR green RT-qPCR assay using FastStart Universal SYBR Green Master (Rox) (Roche; Ref. 04913850001). PCRs were carried out in a StepOnePlus system (Applied Biosystems) with the following thermal profile: 10min at 95°C, 40 cycles of 15 seconds at 95°C and 1 minute at 60°C. Two technical replicates were performed for each sample, and the mean was used to calculate mRNA levels. mRNA levels were normalized to *hprt* mRNA.

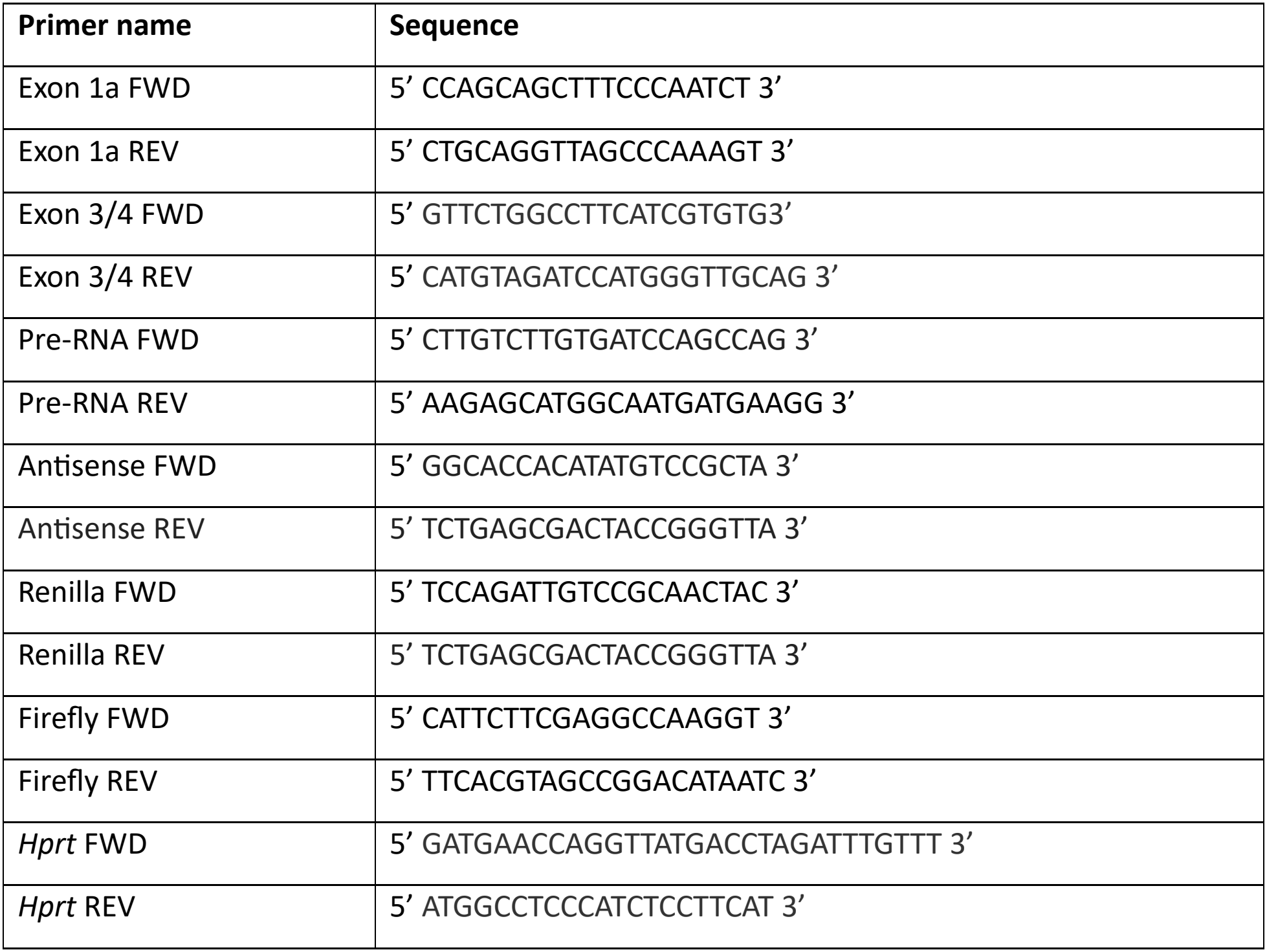

### Library prep bulk RNA sequencing uterus and hippocampus

For RNA isolation, brain tissue and uterus samples were dissected, flash-frozen in liquid nitrogen and stored at -80°C until the day of RNA isolation. Flash-frozen brain tissue was homogenized in 1 ml TRI Reagent (Sigma T9424) using zirconium oxide beads (Next Advance, #ZrOB015) and a Bullet Blender 24 Gold homogenizer (Next Advance). Frozen uterine samples were pulverized using a metal mortar and pestle (produced in-house). The metal components were pre-cooled and maintained on dry ice throughout the procedure to prevent thawing of the tissue. Frozen uterine tissue samples were placed into the pre-cooled mortar and mechanically pulverized into a fine powder. The resulting tissue powder was collected and immediately lysed in TRI reagent for subsequent RNA extraction. The homogenized samples were thoroughly mixed with 200 µl chloroform (Sigma; Ref. 2432). Samples were centrifuged at 16’000 g, at 4°C for 15 min. The aqueous phase was used for RNA purification with the RNeasy Mini kit (Qiagen 74104) or RNeasy Micro kit (Qiagen; Ref. 74004) following the manufacturer’s instructions, including on-column DNaseI-treatment to remove traces of genomic DNA (Qiagen; Ref. 79254). RNA integrity of samples was assessed using an Agilent TapeStation with the kit: Standard Sensitivity RNA ScreenTape Assay (Cat. 5067-5576). RNA quantification was performed using the Thermo Fisher Scientific Qubit and the kit: Qubit RNA BR Assay Kit (Cat. Q10211). cDNA libraries corresponding to mRNA were generated using the TruSeq Stranded mRNA Library Prep, Illumina (Cat. 20020595) starting from 100 ng input RNA. The quality of each library was assessed using an Agilent Fragment Analyzer (High Sensitivity NGS Fragment Analysis Kit (1–6000 bp); Cat. DNF-474-0500). Sequencing on the Element Biosciences AVITI24 using the AVITI 2×75 Sequencing Kit, Cloudbreak Freestyle High Output (Cat. 860-00015) using the following run configuration: 76 cycles for Read 1; 76 cycles for Read 2.

### PacBio long-read sequencing

We conducted PacBio Revio sequencing (one SMRT Cell) on a subset of RiboTRAP-isolated RNA samples from ^45^, including samples derived from SST and PV interneurons. HiFi reads were barcode-demultiplexed using lima (official PacBio Iso-Seq workflow), followed by polyA-tail trimming and removal of artificial concatemers (isoseq refine) to obtain full-length non-chimeric reads (FLNCs). FLNCs were aligned to the mouse reference genome (mm39) using minimap2 (-ax splice:hq -uf --MD --secondary=no) ^46^. SQANTI3 ^47^ was used to classify PacBio reads based on the GENCODE vM34 primary assembly transcriptome ^48^ and to predict their encoded open-reading frames ^49^.

refTSS v4.1 ^42^ and polyASite v2.0 ^43^ catalogs, as well as the presence of human/mouse polyadenylation motifs ^47^, were used to evaluate support for transcript ends. Illumina RNA-seq samples from ^45^ were realigned to mm39 using STAR ^50^ (default mapping parameters; version 2.7) and the resulting splice junctions were used to validate exon-exon junctions identified by PacBio sequencing. After manual inspection, long reads with orthogonal support for their transcription start sites (TSS), splice junctions, and transcription termination sites (TTS) were retained as high-confidence *Oxtr* transcript models. The same criteria were applied to validate the transcript model of the *Oxtr* antisense gene.

Differential exon usage was evaluated using DEXSeq ^51^ (version 1.58.0) in pairwise comparisons based on the GENCODE vM34 reference transcriptome supplemented with the long-read-derived *Oxtr* models (FDR <= 0.1). Following the DEXSeq workflow, exons with variable boundaries were split into non-overlapping exonic counting bins, allowing independent evaluation of each of these exonic segments. Only uniquely mapping reads were used for exon quantification with HTSeq ^52^, using paired-end mode and strand-specific counting (-p yes -s reverse). Splice junction coverage in SST samples was visualized using ggsashimi ^53^. An analogous strategy was used to assess differential exon usage in RNA-seq data from virgin and postpartum uterus samples (FDR <= 0.1). For expression quantification of *Oxtr* sense and the *Oxtr* antisense gene, fragments were counted using feature Counts (-B -C --countReadPairs -Q 255 -p -s 2) ^54^. Fragments per kilobase of transcript per million mapped reads (FPKM) were calculated using edgeR ^55^.

### Immunohistochemistry

Mice at postnatal day 28-30 were deeply anesthetized with ketamine/xylazine (100/10 mg/kg i.p.). Then, *Oxtr^-tdTomato^* mice were trans-cardially perfused with fixative (4% paraformaldehyde (Electron Microscopy Science; Ref. 15710) in 0.1 M phosphate buffer (pH 7.4) and *Oxtr^3xHA^* mice were fixed with 4% paraformaldehyde and 15% picric acid (Sigma; Ref. 80452) in 0.1M phosphate buffer, pH 7.4. After perfusion, brains were post-fixed overnight in fixative at 4°C, washed 3 times with 100 mM phosphate buffer. *Oxtr^3xHA^* brains were kept overnight at 4°C in 30% Sucrose in 0.1M phosphate buffer before cryo-protection in OCT (Tissue TEK O.C.T. compound, Ref 4583). *Oxtr^-3xHA^* brains were cut coronally at 30μm with a Cryostat (Microm HM560, Thermo Scientific). *Oxtr^-tdTomato^* brains were cut coronally at 40 µm with a Vibratome (VT1000S, Leica). The following reagents were used: rabbit anti-RFP antibody (Rockland, 600-401-379), rat anti-HA (Roche, 11867431001), goat anti-SST (Santa Cruz, sc7819), Cy5-conjugated donkey anti-goat (Jackson, 705-175-147) and Cy3-conjugated donkey anti-rat (Jackson, 712-165-153) and Cy3-conjugated donkey anti-rabbit (Jackson, 711-165-152). Brain sections were incubated for 60 minutes in blocking solution containing 0.3% Triton X-100 (Sigma; Ref. T9284) and 3% Bovine Serum Albumin (Sigma; Ref. A9647) in PBS at room temperature. Sections were incubated with primary antibodies in blocking solution overnight at 4°C, washed three times (10 minutes each) with 0.05% Triton X-100 in PBS, followed by incubation for 1.5 hours at room temperature with secondary antibodies in blocking solution. Sections were washed three times with PBS, and DAPI dye (Tocris; Ref. 5748) was co-applied during the final wash at concentration of 1.0 µg/ml. Sections were mounted using Microscope cover glasses 24×60mm (Marienfeld Superior™ 0101242) on Menzel-Gläser microscope slides SUPERFROST® PLUS (Thermo Scientific, J1800AMNZ) with ProLongTM Diamond Antifade Mountant (InvitrogenTM, P36970). Images were acquired at room temperature on an inverted LSM700 confocal microscope (Zeiss) using 20x and 40X Apochromat objectives (numerical aperture 0.45 and 1.30, respectively).

### Mass-spectrometry

#### Sample preparation

N2A cells were transfected with 1 µg of *Oxtr*-expressing plasmid. Following transfection, cells were washed once with 500 µl PBS and incubated in fresh 500 µl PBS. Cells were detached by scraping and collected in 1.5ml tubes. Samples were centrifuged at 500 x g for 10min at 4°C. The supernatant was removed and cell pellets were either processed immediately for mass-spectrometry and stored at -80°C until further use. Following cell lysis, a dilution series of 1, 1:5, 1:25 and 0 was generated with *Oxtr-*expressing N2A and N2A samples. Cell pellets or 200-400 mg of brain tissue was collected and lysed in lysis buffer (5% SDS, 10 mM TCEP, 100 mM triethyloammonium bicarbonate (TEAB), pH 8.5) using zirconium oxide beads (Next Advance, #ZrOB015) and a Bullet Blender 24 Gold homogenizer (Next Advance). Frozen uterine tissue samples were placed into the pre-cooled mortar and mechanically pulverized into a fine powder. The tissue powder was collected and mixed with lysis buffer (5% SDS, 10 mM TCEP, 100 mM triethyloammonium bicarbonate (TEAB), pH 8.5). Sample aliquots containing 20 μg of total proteins were reduced for 10 min at 95 °C and alkylated at 15 mM iodoacetamide for 30 min at 25 °C in the dark. Proteins were purified and digested with the SP3 approach ^56^ using a Fluent liquid handling platform (Tecan Group Ltd., Männedorf, Switzerland). In brief, Speed BeadsTM (Ref. 45152105050250 and Ref. 65152105050250, GE Healthcare) were mixed 1:1, rinsed with water and diluted to the 8 μg/µL stock solution. Samples were adjusted to the final volume of 90 µL and 10 µL of the beads stock solution was added to them. Proteins were bound to the beads by addition of 100 µL of 100% acetonitrile to the samples, which were then incubated for 8 min at RT with a gentle agitation (200 rpm). After, samples were placed on a magnetic rack and incubated for 5 minutes. Supernatants were removed and discarded. The beads were washed twice with 160 µL of 70% (v/v) ethanol and once with 160 of 100% acetonitrile. Samples were placed off the magnetic rack and 50 µL of digestion mix (10 ng/µL of trypsin in 50 mM triethylammonium bicarbonate) was added to them. Digestion was allowed to proceed for 12h at 37°C. After digestion samples were placed back on the magnetic and incubated for 5 minutes. Supernatants containing peptides were collected and dried under vacuum. Before use, peptide samples were dissolved in 0.1% formic acid and an aliquot of a heavy reference peptide mix containing 2 chemically synthesized proteotypic peptides for oxytocin receptor (Spike-Tides, JPT, Berlin, Germany) was spiked into each sample at a concentration of 5 fmol of heavy reference peptides per 1µg of total endogenous protein mass.

#### Targeted PRM-LC-MS analysis of oxytocin receptor

In a first step, parallel reaction-monitoring (PRM) assays ^57^ were generated from a mixture containing 50 fmol of each heavy reference peptide and shotgun data-dependent acquisition (DDA) LC-MS/MS using an Exploris 480 Mass Spectrometer fitted with an Vanquish Neo (both Thermo Fisher Scientific) and a custom-made column heater set to 60°C. Peptides were resolved using a RP-HPLC column (75μm × 30cm) packed in-house with C18 resin (ReproSil Saphir 100 C18, 1.5 μm resin; Dr. Maisch GmbH) at a flow rate of 0.2 μL min-1. The following gradient was used for peptide separation: from 2% B to 8% B over 5 min to 25% B over 40 min to 35% B over 15 min to 95% B over 2 min followed by 11 min at 95% B. Buffer A was 0.1% formic acid in water and buffer B was 80% acetonitrile, 0.1% formic acid in water.

The mass spectrometer was operated in DDA mode. Total cycle time was set to 3s. Each MS1 scan was followed by high-collision-dissociation (HCD) of the most abundant precursor ions with dynamic exclusion set to 30 seconds. For MS1, AGC target was set to 300% with a fill time of 25ms using a resolution of 120,000 FWHM (at 200 m/z). MS2 scans were acquired at a target setting of 100%, maximum accumulation time of 25ms and a resolution of 15,000 FWHM (at 200 m/z). Singly charged ions and ions with unassigned charge state were excluded from triggering MS2 events. The normalized collision energy was set to 27%; the mass isolation window was set to 1.4 m/z and one microscan was acquired for each spectrum.

The acquired raw files were database searched against a mouse database (Uniprot, download date: 2020/04/17, total of 17,469 entries) by the MaxQuant software (Version 1.6.17.0). The search criteria were set as following: full tryptic specificity was required (cleavage after lysine or arginine residues); 3 missed cleavages were allowed; carbamidomethylation (C) was set as fixed modification; Arg10 (R), Lys8 (K) and oxidation (M) as variable modification. The best 6 transitions for each peptide were selected automatically using an in-house software tool and imported to Skyline (version 21.1.0.146 (https://brendanx-uw1.gs.washington.edu/labkey/project/home/software/Skyline/begin.view). A mass isolation lists containing all selected peptide ion masses were exported from Skyline and imported into the Exploris operating software for targeted PRM analysis using the following settings: The resolution of the orbitrap was set to 30k (240k) FWHM (at 200 m/z) for heavy (light) peptide ions and the fill time was set to 50 (500) ms, respectively, to reach a target value of 3000% (3e6 ions). Ion isolation window was set to 0.4 Th and the first mass was fixed to 110 m/z. A MS1 scan using the same settings as for DDA acquisition described above was included in each MS cycle. 250 ng of total peptides per sample were analyzed in biological quadruplicates or quintuplicates. All raw files were imported into Skyline for protein / peptide quantification. To control for variation in sample amounts, total ion intensities per sample (determined by RawMeat, VAST Scientific) were used for normalization. Data analysis was carried out in Excel.

### Quantification and statistical analysis

All experiments were performed in at least three fully independent replications (on different days, with different mice or cell cultures). Details about the number of mice and cultures are provided in the figure legends. Statistical analysis was conducted with R and GraphPad Prism v11. Sample sizes were chosen based on previous experiments and literature surveys. Exclusion criteria used throughout this manuscript were pre-defined. There are detailed descriptions in the respective sections of the methods. Group assignment was defined by genotype. Appropriate statistical tests were chosen based on sample size and are indicated in individual experiments.

## Key resources table

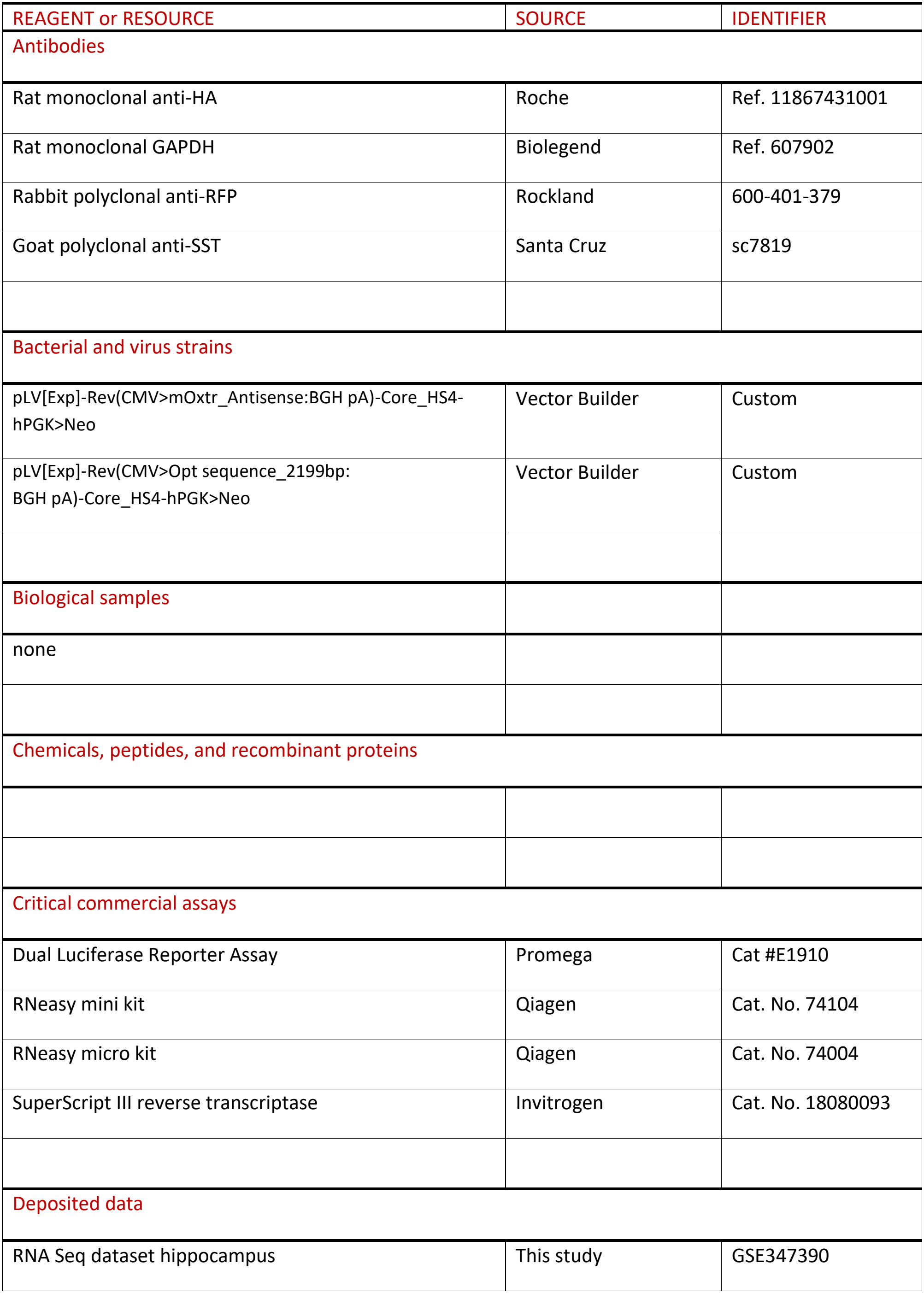
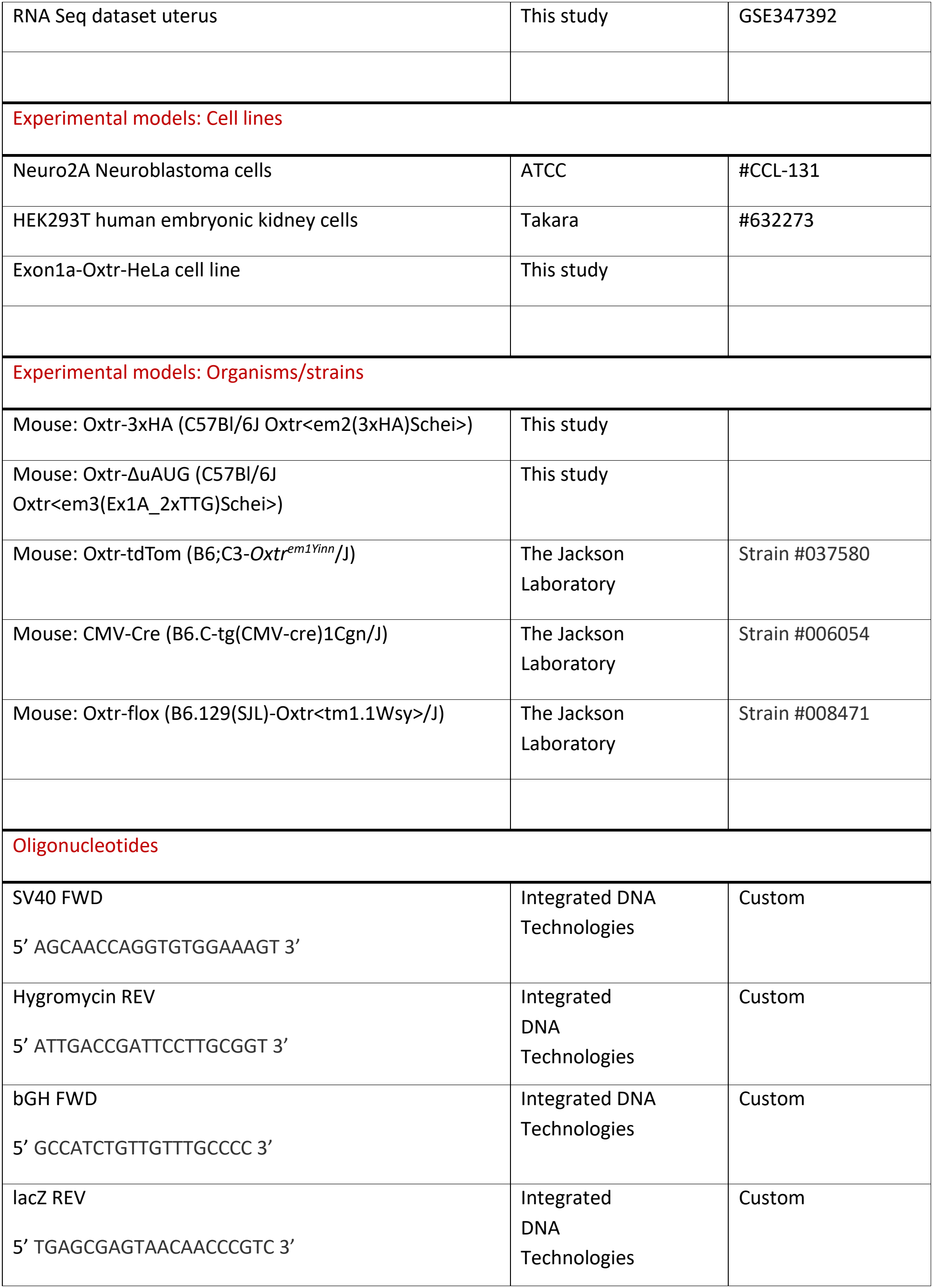
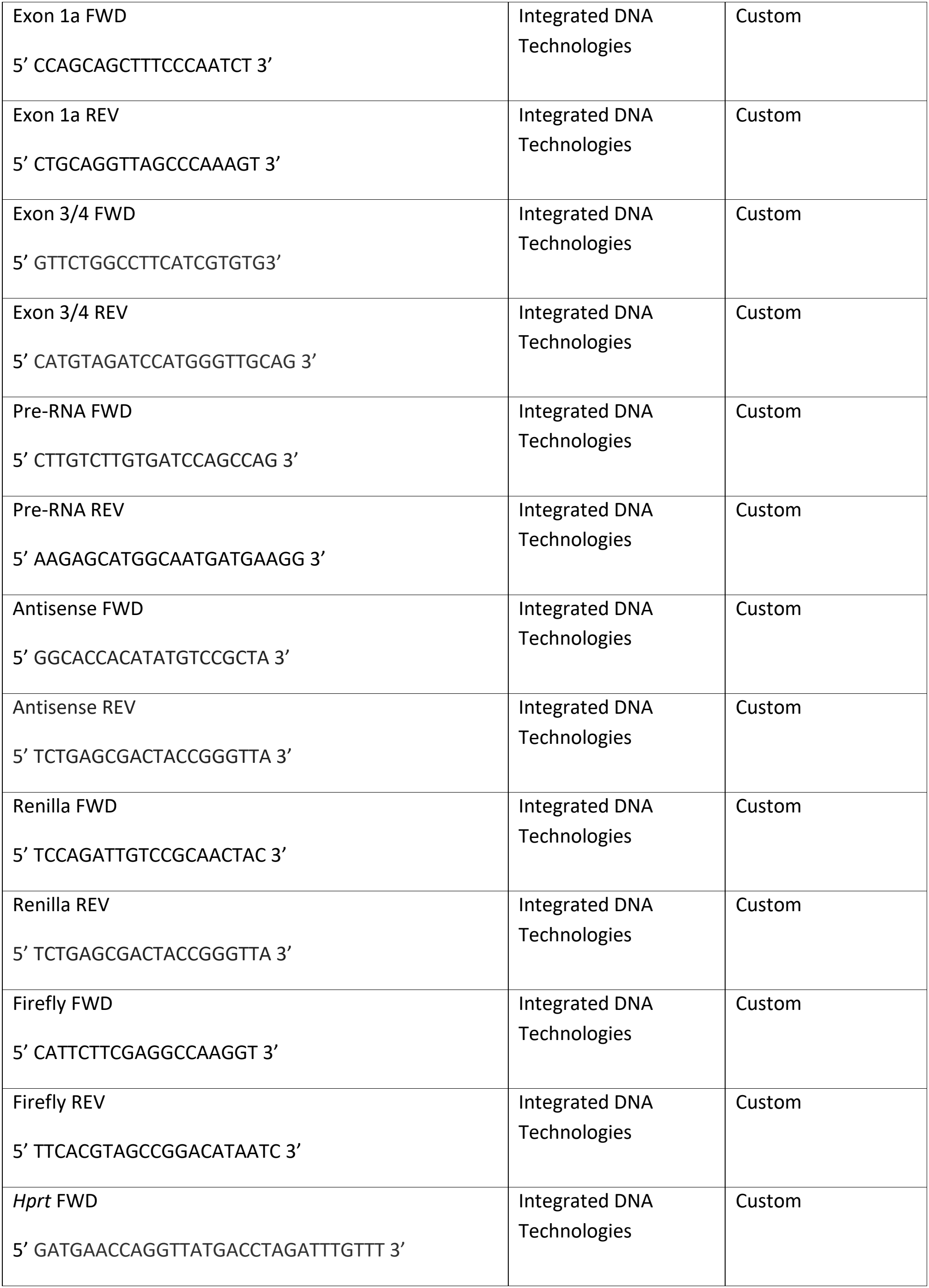
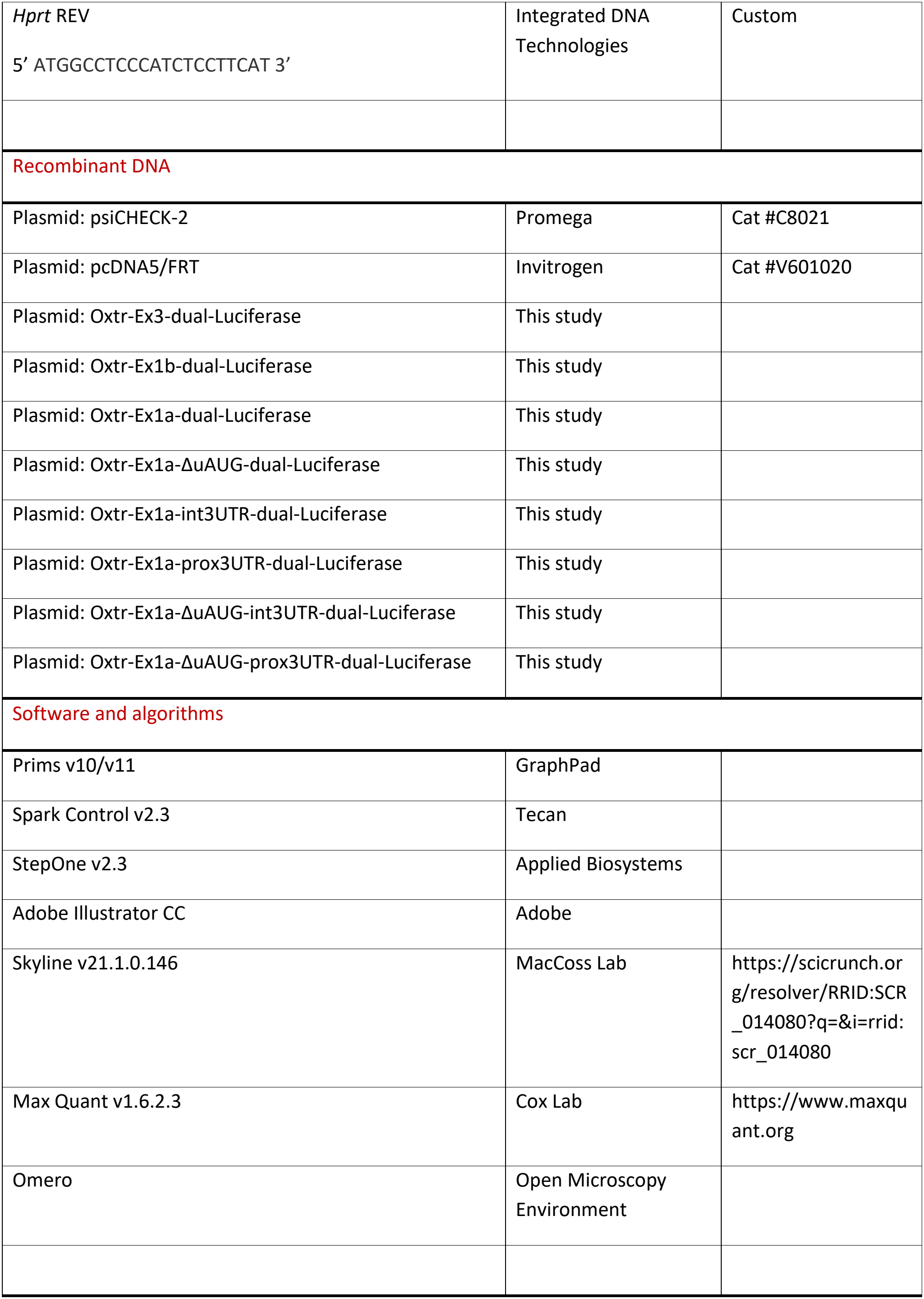
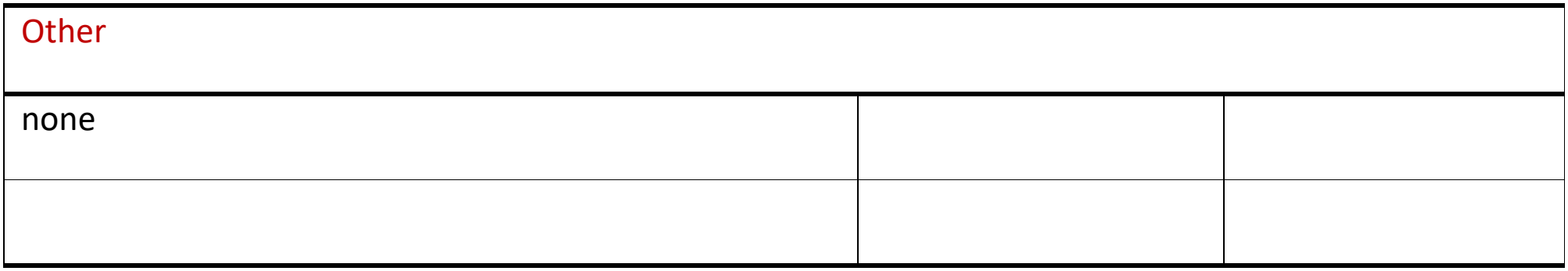

## Supplemental Figures

**Figure S1.**
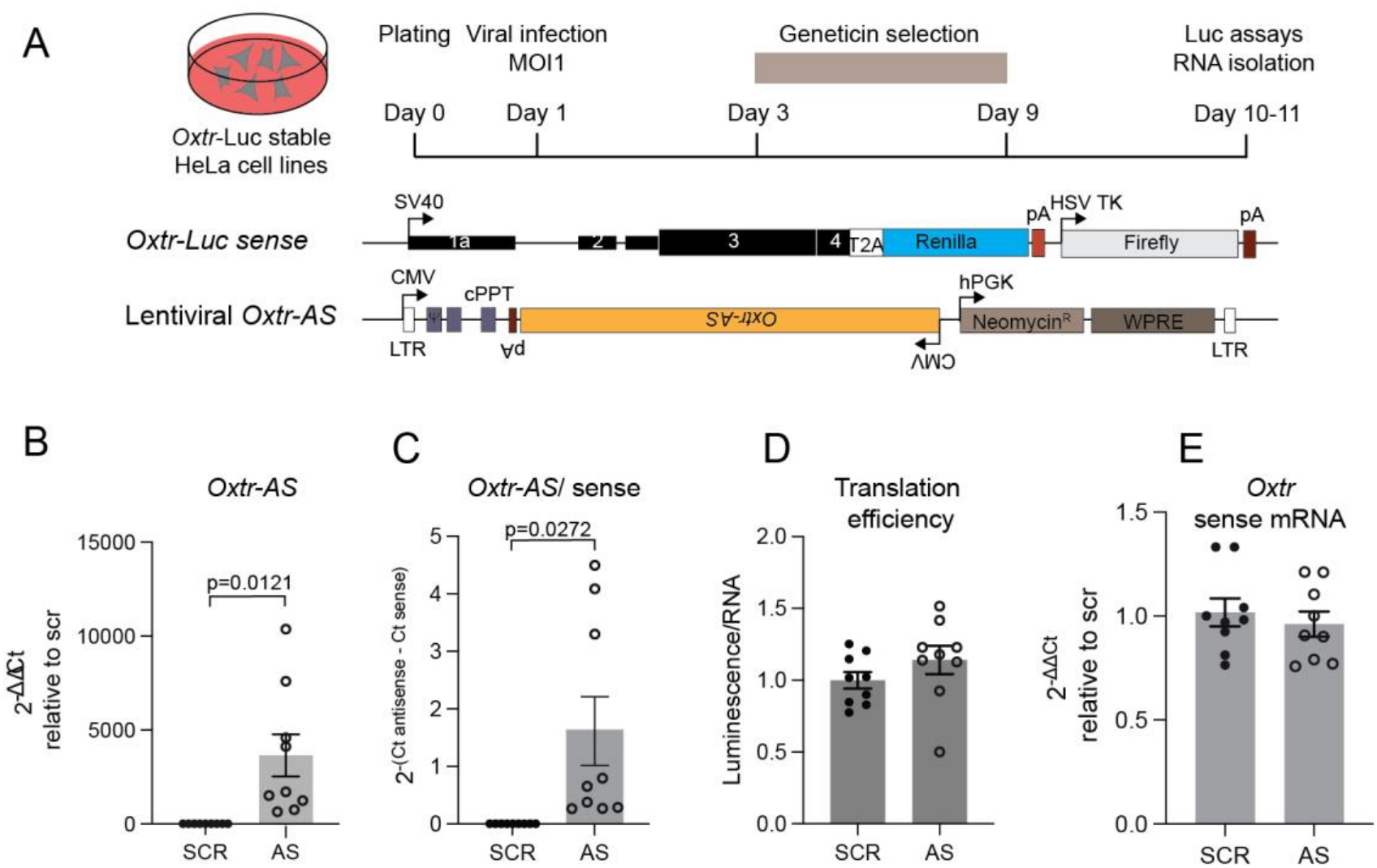
A) Schematic representation of *Oxtr* antisense overexpression experiment. *Oxtr*-expressing HeLa cells are infected with *Oxtr* antisense virus one day after plating with a multiplicity of infection=1. Geneticin selection (300µg/ml) starts two days after viral infection. One day before cell harvesting, medium is exchanged to geneticin-free medium. Schematic of sequences inserted in the stable cell lines and delivered via lentiviral vectors. As a negative control, a virus with a scrambled antisense sequence of equivalent length was applied (SCR). B) Relative *Oxtr-AS* levels determined by qPCR. Mean and SEM with unpaired t-test followed by Welch’s correction. N = 9 cell culture wells, derived from 3 separate experiments. C) *Oxtr-AS* relative to *Oxtr* sense expression in SCR and *Oxtr-AS* expression condition. D) Translation efficiency (Renilla luminescence/Renilla mRNA) in *Oxtr-Luc* cells with lentiviral expression of SCR and *Oxtr-AS*. Renilla luminescence was normalized to firefly luminescence. Mean and SEM with unpaired t-test followed by Welch’s correction. N = 9 cell culture wells, derived from 3 separate experiments. E) Relative *Oxtr* mRNA levels determined by qPCR. Mean and SEM with unpaired t-test followed by Welch’s correction. N = 9 cell culture wells, derived from 3 separate experiments.

**Figure S2.**
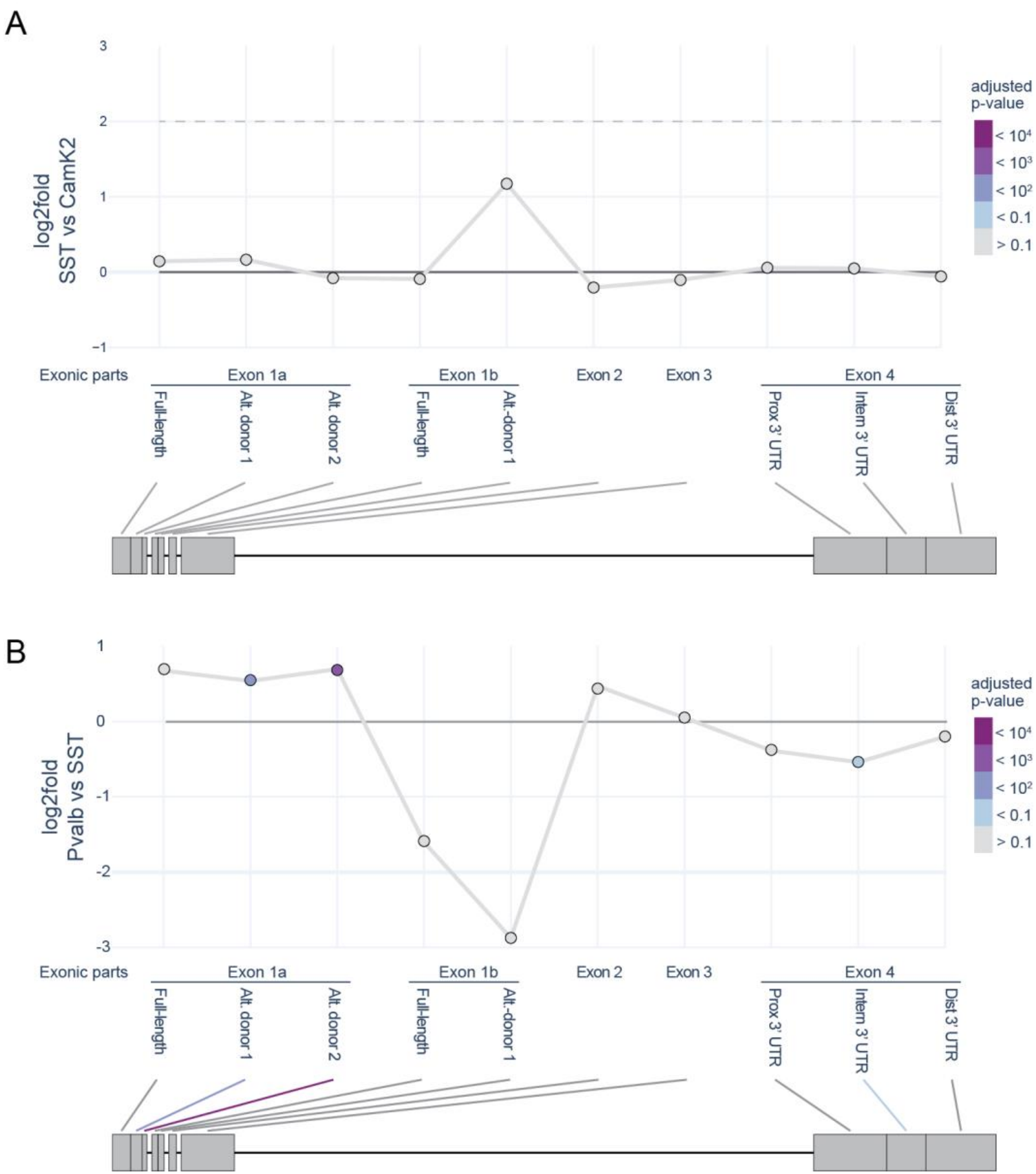
A) Log2fold of relative *Oxtr* exon usage between somatostatin (SST) and calmodulin-dependent protein kinase (CamK2) cells. Log2fold change on the y-axis and exonic parts defined from long-read sequencing on the x-axis. Adjusted p-values are color-coded according to the legend. N = 4 per cell-type, 25-28, neocortex. B) Exon usage plot comparing transcripts isolated by RiboTRAP from *SST^Ires-Cre^::Rpl22^HA/HA^* mice and *Pvalb^Ires-Cre^ ::Rpl22^HA/HA^* mice (PV). Log2fold of relative exon usage on the y-axis and exonic parts defined from long-read sequencing. Adjusted p-values are color-coded according to the legend. N = 4 per cell class, P25-28, neocortex.

**Figure S3.**
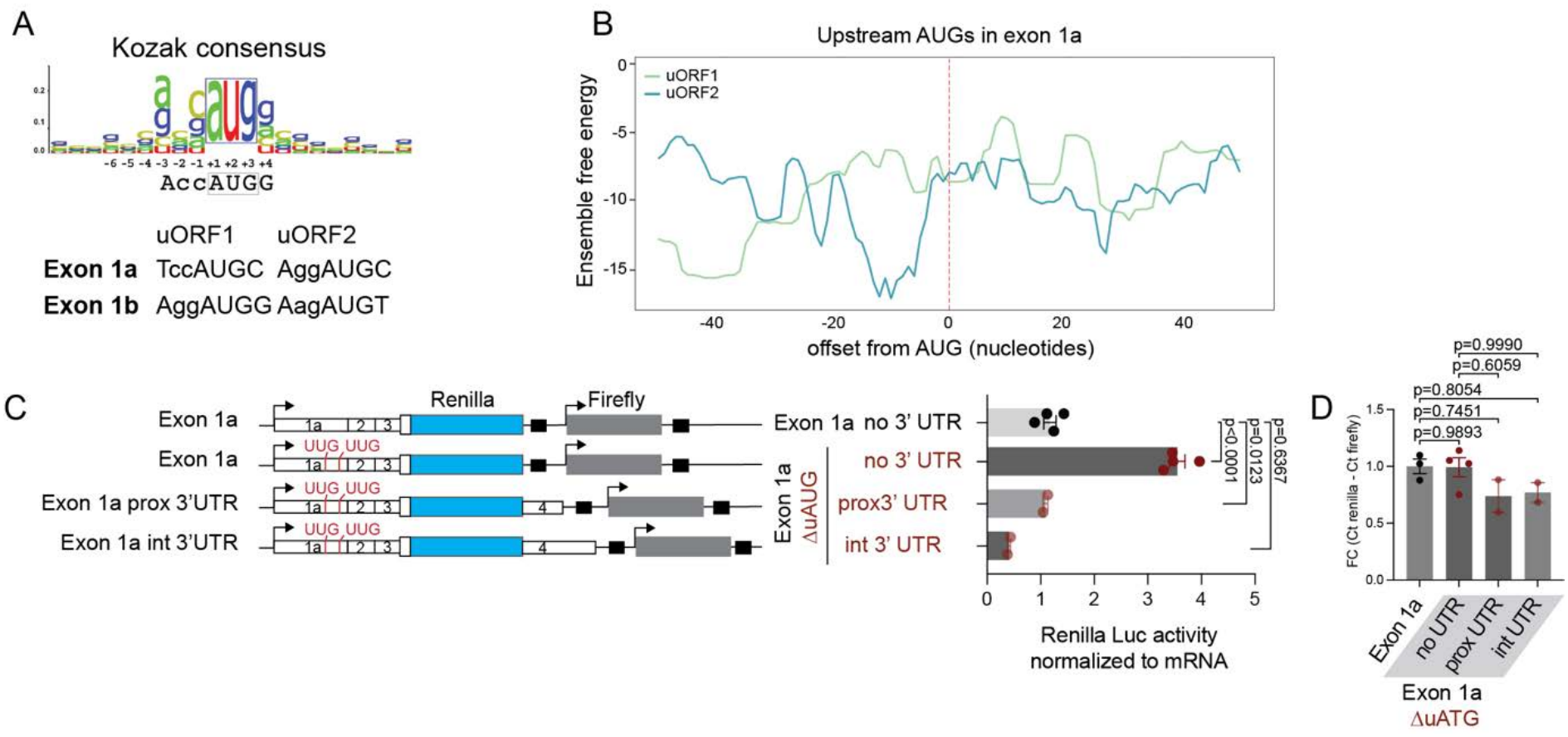
A) Sequence logo of conserved bases (Kozak sequence) around the translation initiation codon. Corresponding nucleotides at the candidate uORF start codons of uORFs 1 and 2 in exon 1a and exon 1b-encoded isoforms are shown. B) Ensemble free energy (EEF) profile in sliding window of 35-nucleotides from upstream AUG start codons (set to 0) plus minus 50 nucleotides in *Oxtr* exon 1a. C) Dual luciferase assay with *Oxtr* wild-type and mutant UTR variants fused after the rLuc translational stop codon. Luciferase activity from Renilla (rLuc) over Firefly (fLuc) normalized to mRNA. N = 2-4 cell culture wells, derived from 2-4 separate experiments. Mean and SEM, with two-way ANOVA followed by Tukey’s multiple comparison test. D) Relative mRNA levels normalized to isoform arising from transcription start at exon 1a, determined by RT-qPCR, N = 2-4 cell cultures, derived from 2-3 separate experiments. Mean and SEM, with two-way ANOVA followed by Tukey’s multiple comparison test.

**Figure S4.**
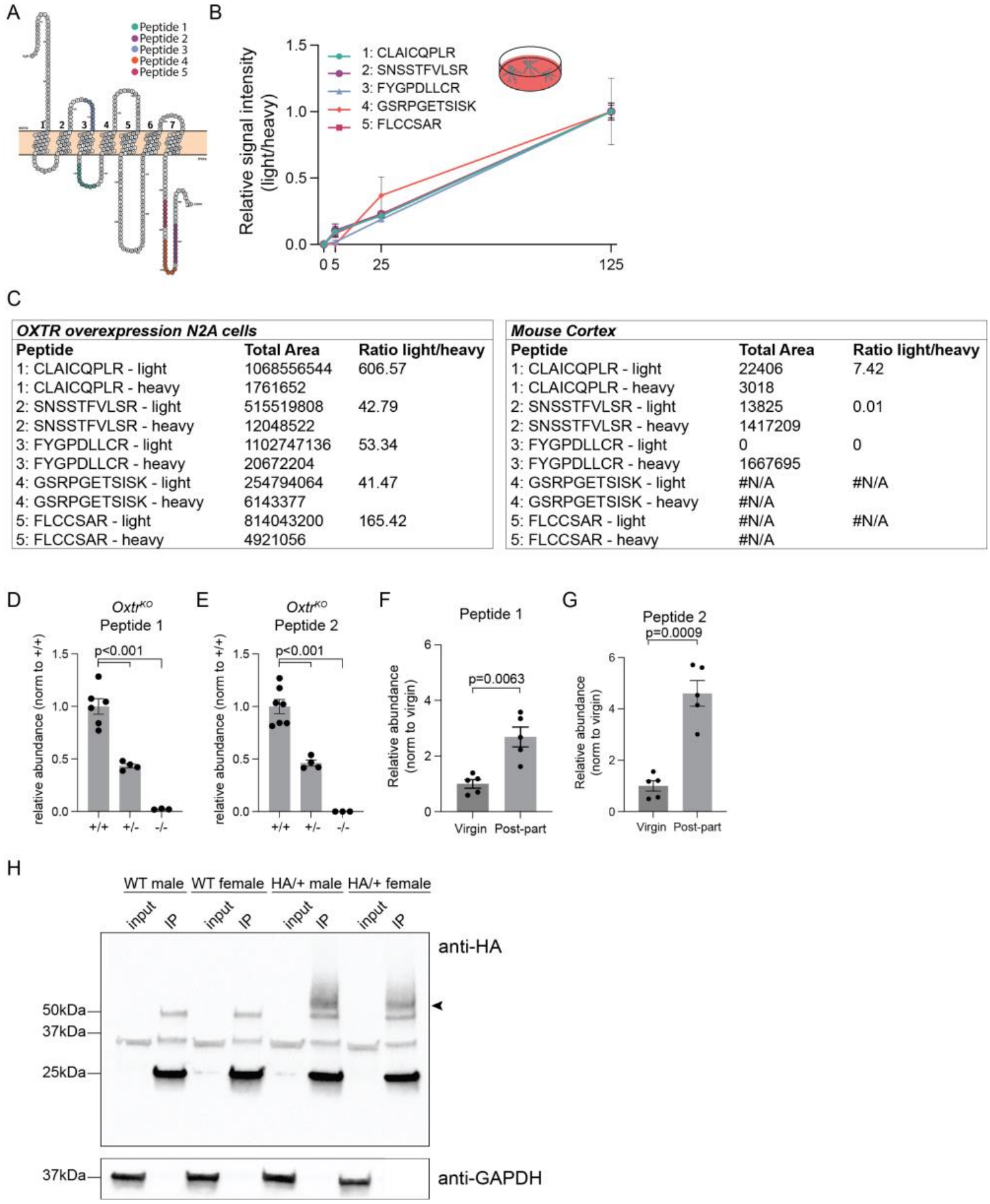
A) Position of proteotypic peptides evaluated for targeted proteomic quantification marked in a schematic depiction of OXTR topology visualized by Protter. B) Quantitative detection of OXTR protein overexpressed in N2A cells by targeted proteomics. levels by targeted mass-spectrometry with heavy peptides. Ratios of light-to-heavy peptide quantifications are displayed for peptide 1 and peptide 2 of Oxtr-transfected neuroblastoma cell lines (N2A) cells, N = 4 cell culture wells. X-axis: relative *Oxtr* plasmid units. C) Table with light and heavy peptide sequences, total areas detected and ratios between light/heavy in OXTR overexpressing neuroblastoma cells (left) and the mouse cortex (right). D) Ratio of light-to-heavy peptide detection are displayed for peptide 1 for *Oxtr^KO^* wild-type (+/+), heterozygous (+/-) and homozygous (-/KO-mice (relative to wild-type). Cortex, N = 3-8 mice per genotype, P29. Mean and SEM, with two-way ANOVA followed by Tukey’s multiple comparison test. E) Ratio of light-to-heavy peptide detection are displayed for peptide 2 for *Oxtr^KO^* wild-type (+/+), heterozygous (+/-) and homozygous (-/-) mice (relative to wild-type). Cortex, N = 3-8 mice per genotype, P29. Mean and SEM, with two-way ANOVA followed by Tukey’s multiple comparison test. F) Ratio of light-to-heavy peptide detection for peptide 1 of post-parturient uterus samples normalized to virgin samples. Mean and SEM with unpaired t-test with Welch’s correction. N = 5 mice per condition, P70-120. G) Ratio of light-to-heavy peptide detection for peptide 2 of post-parturient uterus samples normalized to virgin samples. Mean and SEM with unpaired t-test with Welch’s correction. N = 5 mice per condition, P70-120. H) Western blot of anti-HA immunoprecipitated (IP) and input samples from *Oxtr^+/+^* and heterozygous *Oxtr^3xHA^* male and female mice (P30) probed with anti-HA and anti-GAPDH antibodies. Position of OXTR-HA is indicated with an arrowhead.

## References

1. McCormack, S.E., Blevins, J.E., and Lawson, E.A. (2020). Metabolic Effects of Oxytocin. Endocr Rev 41, 121–145. 10.1210/endrev/bnz012.

2. Carter, C.S., Kenkel, W.M., MacLean, E.L., Wilson, S.R., Perkeybile, A.M., Yee, J.R., Ferris, C.F., Nazarloo, H.P., Porges, S.W., Davis, J.M., et al. (2020). Is Oxytocin “Nature’s Medicine”? Pharmacol Rev 72, 829–861. 10.1124/pr.120.019398.

3. Grinevich, V., and Neumann, I.D. (2021). Brain oxytocin: how puzzle stones from animal studies translate into psychiatry. Molecular Psychiatry 26, 265–279. 10.1038/s41380-020-0802-9.

4. Froemke, R.C., and Young, L.J. (2021). Oxytocin, Neural Plasticity, and Social Behavior. Annual review of neuroscience, 359–381. 10.1146/annurev-neuro-102320-102847.

5. Cochran, D.M., Fallon, D., Hill, M., and Frazier, J.A. (2013). The role of oxytocin in psychiatric disorders: a review of biological and therapeutic research findings. Harv Rev Psychiatry 21, 219–247. 10.1097/HRP.0b013e3182a75b7d.

6. Hermesch, A.C., Kernberg, A.S., Layoun, V.R., and Caughey, A.B. (2024). Oxytocin: physiology, pharmacology, and clinical application for labor management. Am J Obstet Gynecol 230, S729–S739. 10.1016/j.ajog.2023.06.041.

7. Huang, Y., Huang, X., Ebstein, R.P., and Yu, R. (2021). Intranasal oxytocin in the treatment of autism spectrum disorders: A multilevel meta-analysis. Neurosci Biobehav Rev 122, 18–27. 10.1016/j.neubiorev.2020.12.028.

8. Soloff, M.S., Alexandrova, M., and Fernstrom, M.J. (1979). Oxytocin Receptors: Triggers for Parturition and Lactation? Science 204, 1313–1315. 10.1126/science.221972.

9. Meddle, S.L., Bishop, V.R., Gkoumassi, E., van Leeuwen, F.W., and Douglas, A.J. (2007). Dynamic Changes in Oxytocin Receptor Expression and Activation at Parturition in the Rat Brain. Endocrinology 148, 5095–5104. 10.1210/en.2007-0615.

10. Newmaster, K.T., Nolan, Z.T., Chon, U., Vanselow, D.J., Weit, A.R., Tabbaa, M., Hidema, S., Nishimori, K., Hammock, E.A.D., and Kim, Y. (2020). Quantitative cellular-resolution map of the oxytocin receptor in postnatally developing mouse brains. Nat Commun 11, 1885. 10.1038/s41467-020-15659-1.

11. Olazabal, D.E., and Young, L.J. (2006). Species and individual differences in juvenile female alloparental care are associated with oxytocin receptor density in the striatum and the lateral septum. Horm Behav 49, 681–687. 10.1016/j.yhbeh.2005.12.010.

12. Curley, J.P., Davidson, S., Bateson, P., and Champagne, F.A. (2009). Social enrichment during postnatal development induces transgenerational effects on emotional and reproductive behavior in mice. Frontiers in Behavioral Neuroscience 3, 1–14. 10.3389/neuro.08.025.2009.

13. Francis, D.D., Young, L.J., Meaney, M.J., and Insel, T.R. (2002). Naturally occurring differences in maternal care are associated with the expression of oxytocin and vasopressin (V1a) receptors: gender differences. J Neuroendocrinol 14, 349–353. 10.1046/j.0007-1331.2002.00776.x.

14. Muller, S., Sicorello, M., Moser, D., Frach, L., Limberg, A., Gumpp, A.M., Ramo-Fernandez, L., Kohler-Dauner, F., Fegert, J.M., Waller, C., et al. (2023). The DNA methylation landscape of the human oxytocin receptor gene (OXTR): data-driven clusters and their relation to gene expression and childhood adversity. Transl Psychiatry 13, 265. 10.1038/s41398-023-02548-6.

15. Gouin, J.P., Zhou, Q.Q., Booij, L., Boivin, M., Cote, S.M., Hebert, M., Ouellet-Morin, I., Szyf, M., Tremblay, R.E., Turecki, G., and Vitaro, F. (2017). Associations among oxytocin receptor gene (OXTR) DNA methylation in adulthood, exposure to early life adversity, and childhood trajectories of anxiousness. Sci Rep 7, 7446. 10.1038/s41598-017-07950-x.

16. Inoue, K., Ford, C.L., Horie, K., and Young, L.J. (2022). Oxytocin receptors are widely distributed in the prairie vole (Microtus ochrogaster) brain: Relation to social behavior, genetic polymorphisms, and the dopamine system. Journal of Comparative Neurology, 1–20. 10.1002/CNE.25382.

17. Inoue, Y.U., Kurumiya, E., Tany, R., Koike, E., Asami, J., Masuho, I., and Inoue, T. (2026). Genome editing-based refinement of GPCR visualization in mice using the oxytocin receptor as a model. Sci Rep 16. 10.1038/s41598-026-50956-7.

18. Jurek, B., and Neumann, I.D. (2018). The oxytocin receptor: from intracellular signaling to behavior. Physiol Rev 98, 1805–1908. 10.1152/physrev.00031.2017.-The.

19. Danoff, J.S., Wroblewski, K.L., Graves, A.J., Quinn, G.C., Perkeybile, A.M., Kenkel, W.M., Lillard, T.S., Parikh, H.I., Golino, H.F., Gregory, S.G., et al. (2021). Genetic, epigenetic, and environmental factors controlling oxytocin receptor gene expression. Clinical Epigenetics 13. 10.1186/s13148-021-01017-5.

20. Mamrut, S., Harony, H., Sood, R., Shahar-Gold, H., Gainer, H., Shi, Y.J., Barki-Harrington, L., and Wagner, S. (2013). DNA Methylation of Specific CpG Sites in the Promoter Region Regulates the Transcription of the Mouse Oxytocin Receptor. PLOS ONE 8. 10.1371/journal.pone.0056869.

21. Nance, M.G., Sullivan, K.M., and Puglia, M.H. (2025). The impact of the early environment on oxytocin receptor epigenetics and potential therapeutic implications. Pediatr Res 97, 1290–1304. 10.1038/s41390-024-03563-z.

22. Towers, A.J., Xie, W., Jiang, Y.-h., Tremblay, M.W., Chung, L., Li, X.-l., Bey, A.L., Xu, S., Kim, Y., Kong, X., and Gregory, S. (2018). Epigenetic dysregulation of Oxtr in Tet1 - deficient mice has implications for neuropsychiatric disorders Find the latest version : Epigenetic dysregulation of Oxtr in Tet1 -deficient mice has implications for neuropsychiatric disorders. JCI Insight 3, e120592.

23. Kimura, T., Tanizawa, O., Mori, K., Brownstein, M.J., and Okayama, H. (1992). Structure and expression of a human oxytocin receptor. Nature 356, 526–529. 10.1038/356526a0.

24. Kubota, Y., Kimura, T., Hashimoto, K., Tokugawa, Y., Nobunaga, K., Azuma, C., Saji, F., and Murata, Y. (1996). Structure and expression of the mouse oxytocin receptor gene’. 1996.

25. Danoff, J.S., Page, E.A., Perkeybile, A.M., Kenkel, W.M., Yee, J.R., Ferris, C.F., Carter, C.S., and Connelly, J.J. (2023). Transcriptional diversity of the oxytocin receptor in prairie voles: mechanistic implications for behavioral neuroscience and maternal physiology. Front. Genet. 14. 10.3389/fgene.2023.1225197.

26. Furlanis, E., Traunmüller, L., Fucile, G., and Scheiffele, P. (2019). Landscape of ribosome-engaged transcript isoforms reveals extensive neuronal-cell-class-specific alternative splicing programs. Nature Neuroscience 22, 1709–1717. 10.1038/s41593-019-0465-5.

27. Lizio, M., Harshbarger, J., Shimoji, H., Severin, J., Kasukawa, T., Sahin, S., Abugessaisa, I., Fukuda, S., Hori, F., Ishikawa-Kato, S., et al. (2015). Gateways to the FANTOM5 promoter level mammalian expression atlas. Genome Biol 16, 22. 10.1186/s13059-014-0560-6.

28. Gruber, A.J., Schmidt, R., Gruber, A.R., Martin, G., Ghosh, S., Belmadani, M., Keller, W., and Zavolan, M. (2016). A comprehensive analysis of 3’ end sequencing data sets reveals novel polyadenylation signals and the repressive role of heterogeneous ribonucleoprotein C on cleavage and polyadenylation. Genome Res 26, 1145–1159. 10.1101/gr.202432.115.

29. Ozsolak, F., Kapranov, P., Foissac, S., Kim, S.W., Fishilevich, E., Monaghan, A.P., John, B., and Milos, P.M. (2010). Comprehensive Polyadenylation Site Maps in Yeast and Human Reveal Pervasive Alternative Polyadenylation. Cell 143, 1018–1029. 10.1016/j.cell.2010.11.020.

30. Pelechano, V., and Steinmetz, L.M. (2013). Gene regulation by antisense transcription. Nature Reviews Genetics 14, 880–893. 10.1038/nrg3594.

31. Werner, A., Kanhere, A., Wahlestedt, C., and Mattick, J.S. (2024). Natural antisense transcripts as versatile regulators of gene expression. Nature Reviews Genetics 25, 730–744. 10.1038/s41576-024-00723-z.

32. Halley, P., Khorkova, O., and Wahlestedt, C. (2013). Natural antisense transcripts as therapeutic targets. Drug Discov Today Ther Strateg 10, e119–e125. 10.1016/j.ddstr.2013.03.001.

33. Yoshida, M., Takayanagi, Y., Ichino-Yamashita, A., Sato, K., Sugimoto, Y., Kimura, T., and Nishimori, K. (2019). Functional Hierarchy of Uterotonics Required for Successful Parturition in Mice. Endocrinology 160, 2800–2810. 10.1210/en.2019-00499.

34. Cho, J., Yu, N.-K., Choi, J.-H., Sim, S.-E., Kang, S.J., Kwak, C., Lee, S.-W., Kim, J.-i., Choi, D.I., Kim, V.N., and Kaang, B.-K. (2015). Multiple repressive mechanisms in the hippocampus during memory formation. Science 350, 82–87. 10.1126/science.aac7368.

35. Gould, B.R., and Zingg, H.H. (2003). Mapping oxytocin receptor gene expression in the mouse brain and mammary gland using an oxytocin receptor-LacZ reporter mouse. Neuroscience 122, 155–167. 10.1016/s0306-4522(03)00283-5.

36. Inoue, Y.U., Miwa, H., Hori, K., Kaneko, R., Morimoto, Y., Koike, E., Asami, J., Kamijo, S., Yamada, M., Hoshino, M., and Inoue, T. (2022). Targeting Neurons with Functional Oxytocin Receptors: A Novel Set of Simple Knock-In Mouse Lines for Oxytocin Receptor Visualization and Manipulation. eNeuro 9. 10.1523/ENEURO.0423-21.2022.

37. Sudmant, P.H., Lee, H., Dominguez, D., Heiman, M., and Burge, C.B. (2018). Widespread Accumulation of Ribosome-Associated Isolated 3′ UTRs in Neuronal Cell Populations of the Aging Brain. Cell Reports 25, 2447–2456.e2444. 10.1016/j.celrep.2018.10.094.

38. Kocabas, A., Duarte, T., Kumar, S., and Hynes, M.A. (2015). Widespread Differential Expression of Coding Region and 3’ UTR Sequences in Neurons and Other Tissues. Neuron 88, 1149–1156. 10.1016/j.neuron.2015.10.048.

39. Mercer, T.R., Wilhelm, D., Dinger, M.E., Solda, G., Korbie, D.J., Glazov, E.A., Truong, V., Schwenke, M., Simons, C., Matthaei, K.I., et al. (2011). Expression of distinct RNAs from 3’ untranslated regions. Nucleic Acids Res 39, 2393–2403. 10.1093/nar/gkq1158.

40. Neumann, I.D. (2008). Brain oxytocin: a key regulator of emotional and social behaviours in both females and males. J Neuroendocrinol 20, 858–865. 10.1111/j.1365-2826.2008.01726.x.

41. Mattick, J.S., Amaral, P.P., Carninci, P., Carpenter, S., Chang, H.Y., Chen, L.L., Chen, R., Dean, C., Dinger, M.E., Fitzgerald, K.A., et al. (2023). Long non-coding RNAs: definitions, functions, challenges and recommendations. Nat Rev Mol Cell Biol 24, 430–447. 10.1038/s41580-022-00566-8.

42. Abugessaisa, I., Noguchi, S., Hasegawa, A., Kondo, A., Kawaji, H., Carninci, P., and Kasukawa, T. (2019). refTSS: A Reference Data Set for Human and Mouse Transcription Start Sites. J Mol Biol 431, 2407–2422. 10.1016/j.jmb.2019.04.045.

43. Herrmann, C.J., Schmidt, R., Kanitz, A., Artimo, P., Gruber, A.J., and Zavolan, M. (2020). PolyASite 2.0: a consolidated atlas of polyadenylation sites from 3’ end sequencing. Nucleic Acids Res 48, D174–D179. 10.1093/nar/gkz918.

44. Kaiser, C., Dobrikova, E.Y., Bradrick, S.S., Shveygert, M., Herbert, J.T., and Gromeier, M. (2008). Activation of cap-independent translation by variant eukaryotic initiation factor 4G in vivo. RNA 14, 2170–2182. 10.1261/rna.1171808.

45. Furlanis, E., Traunmuller, L., Fucile, G., and Scheiffele, P. (2019). Landscape of ribosome-engaged transcript isoforms reveals extensive neuronal-cell-class-specific alternative splicing programs. Nature neuroscience 22, 1709–1717. 10.1038/s41593-019-0465-5.

46. Li, H. (2018). Minimap2: pairwise alignment for nucleotide sequences. Bioinformatics 34, 3094–3100. 10.1093/bioinformatics/bty191.

47. Pardo-Palacios, F.J., Arzalluz-Luque, A., Kondratova, L., Salguero, P., Mestre-Tomas, J., Amorin, R., Estevan-Morio, E., Liu, T., Nanni, A., McIntyre, L., et al. (2024). SQANTI3: curation of long-read transcriptomes for accurate identification of known and novel isoforms. Nat Methods 21, 793–797. 10.1038/s41592-024-02229-2.

48. Frankish, A., Diekhans, M., Jungreis, I., Lagarde, J., Loveland, J.E., Mudge, J.M., Sisu, C., Wright, J.C., Armstrong, J., Barnes, I., et al. (2021). Gencode 2021. Nucleic Acids Res 49, D916–D923. 10.1093/nar/gkaa1087.

49. Borodovsky, M., and Lomsadze, A. (2011). Eukaryotic gene prediction using GeneMark.hmm-E and GeneMark-ES. Curr Protoc Bioinformatics Chapter 4, 4 6 1–4 6 10. 10.1002/0471250953.bi0406s35.

50. Dobin, A., Davis, C.A., Schlesinger, F., Drenkow, J., Zaleski, C., Jha, S., Batut, P., Chaisson, M., and Gingeras, T.R. (2013). STAR: ultrafast universal RNA-seq aligner. Bioinformatics 29, 15–21. 10.1093/bioinformatics/bts635.

51. Anders, S., Reyes, A., and Huber, W. (2012). Detecting differential usage of exons from RNA-seq data. Genome Res 22, 2008–2017. 10.1101/gr.133744.111.

52. Anders, S., Pyl, P.T., and Huber, W. (2015). HTSeq--a Python framework to work with high-throughput sequencing data. Bioinformatics 31, 166–169. 10.1093/bioinformatics/btu638.

53. Garrido-Martin, D., Palumbo, E., Guigo, R., and Breschi, A. (2018). ggsashimi: Sashimi plot revised for browser- and annotation-independent splicing visualization. PLoS Comput Biol 14, e1006360. 10.1371/journal.pcbi.1006360.

54. Liao, Y., Smyth, G.K., and Shi, W. (2014). featureCounts: an efficient general purpose program for assigning sequence reads to genomic features. Bioinformatics 30, 923–930. 10.1093/bioinformatics/btt656.

55. Robinson, M.D., McCarthy, D.J., and Smyth, G.K. (2010). edgeR: a Bioconductor package for differential expression analysis of digital gene expression data. Bioinformatics 26, 139–140. 10.1093/bioinformatics/btp616.

56. Hughes, C.S., Moggridge, S., Muller, T., Sorensen, P.H., Morin, G.B., and Krijgsveld, J. (2019). Single-pot, solid-phase-enhanced sample preparation for proteomics experiments. Nat Protoc 14, 68–85. 10.1038/s41596-018-0082-x.

57. Peterson, A.C., Russell, J.D., Bailey, D.J., Westphall, M.S., and Coon, J.J. (2012). Parallel reaction monitoring for high resolution and high mass accuracy quantitative, targeted proteomics. Mol Cell Proteomics 11, 1475–1488. 10.1074/mcp.O112.020131.

